# Interferon regulatory factor 1 confers species- and virus-specific activities of interferon gamma via aconitate decarboxylase 1

**DOI:** 10.64898/2026.12.20.775266

**Authors:** Gaurav Kumar Chaubey, Eli Perlin, Ata Canbaz, Cuncai Guo, Leyla Kornegay, Margaret Barry, Amy P. Sansone, Brittany Durham, Zhiqiang Xu, Surendra Kumar Prajapat, Lynne Foster, Caitlyn Chitwood, Somya Aggarwal, Eden Xue, Alex Zhuravel, Sharmila Nair, Michael R. McAllaster, Brian D. Muegge, Dustin Baldridge, Tarin Bigley, Paul M. Hime, Anthony Orvedahl

**Author notes:** these authors contributed equally (Gaurav Kumar Chaubey, Eli Perlin).

## Abstract

Aconitate decarboxylase 1 (Acod1) is robustly induced in activated macrophages, though its regulation and antiviral role are incompletely understood. We found interferon gamma (IFNγ) markedly induced *Acod1* in macrophages, acting synergistically with lipopolysaccharide (LPS) and tumor necrosis factor (TNF), which depended on autocrine TNF. Signal transducer and activator of transcription 1 (Stat1), interferon regulatory factor 1 (Irf1), and nuclear factor kappa B (NF-κB) cooperatively mediated IFNγ and TNF synergy, while the LPS response required distinct factors. In IFNγ-activated macrophages, *Acod1* was required to potentiate an Irf1-regulated IFN-stimulated gene program and for select Irf1-mediated antiviral activities. An experimentally validated, evolutionarily conserved IRF1-binding site in the *ACOD1* promoter containing a fixed nucleotide transition in nearly all extant humans was associated with blunted *ACOD1* induction in human macrophages. This study further defines an IFNγ–Irf1–Acod1 antiviral axis and reveals a human-specific divergence with implications for translating mouse studies of Acod1 biology.

**One Sentence Summary:** IFNγ signaling regulates Acod1 expression through Irf1 in antiviral immunity and species-specific macrophage responses.

## INTRODUCTION

Acod1 (also referred to as Immune-responsive gene 1) is a nuclear-encoded enzyme that translocates to mitochondria and catalyzes the conversion of cis-aconitate into the immunometabolite itaconate (ITA), primarily in activated macrophages and other myeloid cells (1–3). Under homeostatic conditions, macrophages exhibit low basal expression of Acod1 but robustly induce it in response to infection or inflammatory stimuli. Itaconate production has been associated with a wide array of immunomodulatory and antimicrobial activities, necessitating a deeper understanding of Acod1 regulatory factors and contexts relevant to its activities (1, 4).

First identified in LPS-stimulated RAW macrophages, Acod1 was subsequently shown to be strongly induced by proinflammatory cytokines IFNγ and TNF (5, 6). Various pathogen and immune triggers of its induction have been identified and extensively reviewed (1). Recently, interferon regulatory factor 1 (*Irf1*) was shown by siRNA depletion to play a role in Acod1 induction in LPS-treated macrophages (7) and in Zika virus (ZIKV)-infected neurons (8). Acod1 expression is also diminished in *Irf1^-/-^* murine macrophages overexpressing TFEB (9). Although IRF1 is a well-characterized mediator of IFNγ-induced transcriptional programs (10, 11), its role in Acod1 regulation downstream of IFNγ and other mediators is incompletely understood. Additional factors likely mediate IFNγ induction of Acod1, as *Rela*-deficient embryonic fibroblasts show diminished expression (12). Similarly, additional pathways downstream of LPS likely play an important role, as a STING/Myd88/Irf3/Jun axis was identified as a key mediator of Acod1 expression (13). IFNγ activates JAK1-Stat1 and IKKβ-dependent NF-κB signaling, promoting a protective transcriptional response that limits ROS accumulation and mitochondrial damage (12). *Mycobacterium tuberculosis* (Mtb) infection triggers expression of *Acod1* in macrophages through IFN (alpha/beta) receptor 1 (Ifnar1) and Stat1 signaling, further highlighting a role for IFN signaling in Acod1 regulation (14). Mtb also induces *Acod1* expression in macrophages through coordinated Tlr2–Myd88–NF-κB and Sting–Ifnar1 signaling (15). While these studies demonstrate that multiple key immune signaling pathways converge to drive Acod1 induction in different contexts, with a role for IFNs, fundamental questions about the factors mediating Acod1 regulation downstream of IFN remain unanswered.

Acod1 is induced in virally infected cells, and ITA modulates viral infectivity. Viral inducers include influenza A virus (IAV) (16, 17), severe acute respiratory syndrome coronavirus 2 (SARS-CoV-2) (18), herpes simplex virus-1 (HSV-1) (19), respiratory syncytial virus (20), human metapneumovirus (hMPV) (21), and vesicular stomatitis virus (VSV) (16, 19). *Acod1* is induced in ZIKV-infected neurons and limits viral replication through Zbp1-Ripk3 signaling (8). While *Acod1* was initially found to be dispensable in host protection during IAV (22), a separate study indicated a role with a proposed anti-inflammatory mechanism for ITA in monocytes and macrophages (17). ITA and a cell-permeable analog, 4-octyl itaconate (4-OI), also exert context-dependent effects during viral infections. While 4-OI restricts SARS-CoV-2 and IAV replication through NRF2 activation and CRM1 inhibition (23, 24), another study showed proviral effects for IAV, VSV, and HSV-1 through GDI2 modification (16). Therefore, the precise role of Acod1 and ITA in host defense against viruses remains incompletely understood.

Here we used *Acod1* as a model immune-regulated gene to understand regulatory mechanisms in activated macrophages, identifying Irf1 as a critical regulator of *Acod1* induction in cooperation with TNF in response to IFNγ. We determined select roles of Acod1 in susceptibility or resistance to viral infections in vivo and in infected macrophages and identified species-specific differences in activity between human and mouse regulation. Together, these findings expand our understanding of the regulatory mechanisms and functional activities of a key immunometabolism regulator, Acod1.

## RESULTS

### IFNγ and TNF synergistically induce *Acod1* in activated macrophages, and Irf1 is necessary for this activity

To understand the cell-type and stimulus specificity of *Acod1* induction, we challenged primary and transformed macrophage cell models with a range of activating stimuli. *Acod1* was robustly induced in multiple macrophage cell types, including murine bone marrow-derived macrophages (BMDMs), M-CSF-differentiated Hoxb8 conditionally immortalized macrophages (M-CIMs), GM-CSF-differentiated CIMs (GM-CIMs), and murine ex vivo alveolar macrophages (mexAM), with relatively minimal induction in a mouse lung epithelial cell line (MLE12) (**Fig. 1A**). IFNγ robustly induced *Acod1* on its own and in combination with other activating compounds. BV2 microglial cells recapitulated primary and conditionally transformed macrophages with respect to IFNγ activity, supporting their use as a model macrophage cell line for our further studies. As an orthogonal analysis, we compared *Acod1* expression in published data from a TF-SEQ method in wild-type BMDMs treated with diverse immune stimuli, which showed inferred Irf1 transcriptional activity for *Acod1*, along with *Ccl5* and *Gbp5* (**Fig. S1A**) (25). *Acod1*, *Ccl5*, *Gbp5*, *Cxcl10*, and *Ifnb* comprise a gene set identified as uniquely regulated by LPS in a separate multi-omics analysis, though the study indicated this gene set was regulated in a *Rela*-, *Trif*-, and *Irf3*-dependent manner (26). As IFNγ and TNF robustly induced *Acod1*, we sought to determine the host factors required for this activity and their relative role in response to LPS. As Irf1 has been shown to regulate *Acod1* in various contexts (7, 8, 10), we quantified the kinetics of *Acod1* induction in relation to *Irf1*. Acod1 was minimally detected in untreated cells but increased starting at 6 h, with Acod1 protein rising out to 48 h (**Fig. 1B**). Irf1 expression increased early (between 6 and 12 h post stimulation), followed by a decrease at later timepoints (24–48 h) (**Fig. 1C**). The induction phase of *Acod1* transcripts corresponded to Irf1 protein levels and plateaued over 48 h (**Fig. 1D**). These data indicated Irf1 is associated with the initial induction of *Acod1* but led us to consider whether additional factors contribute to sustained expression at later timepoints.

**Fig. 1.**
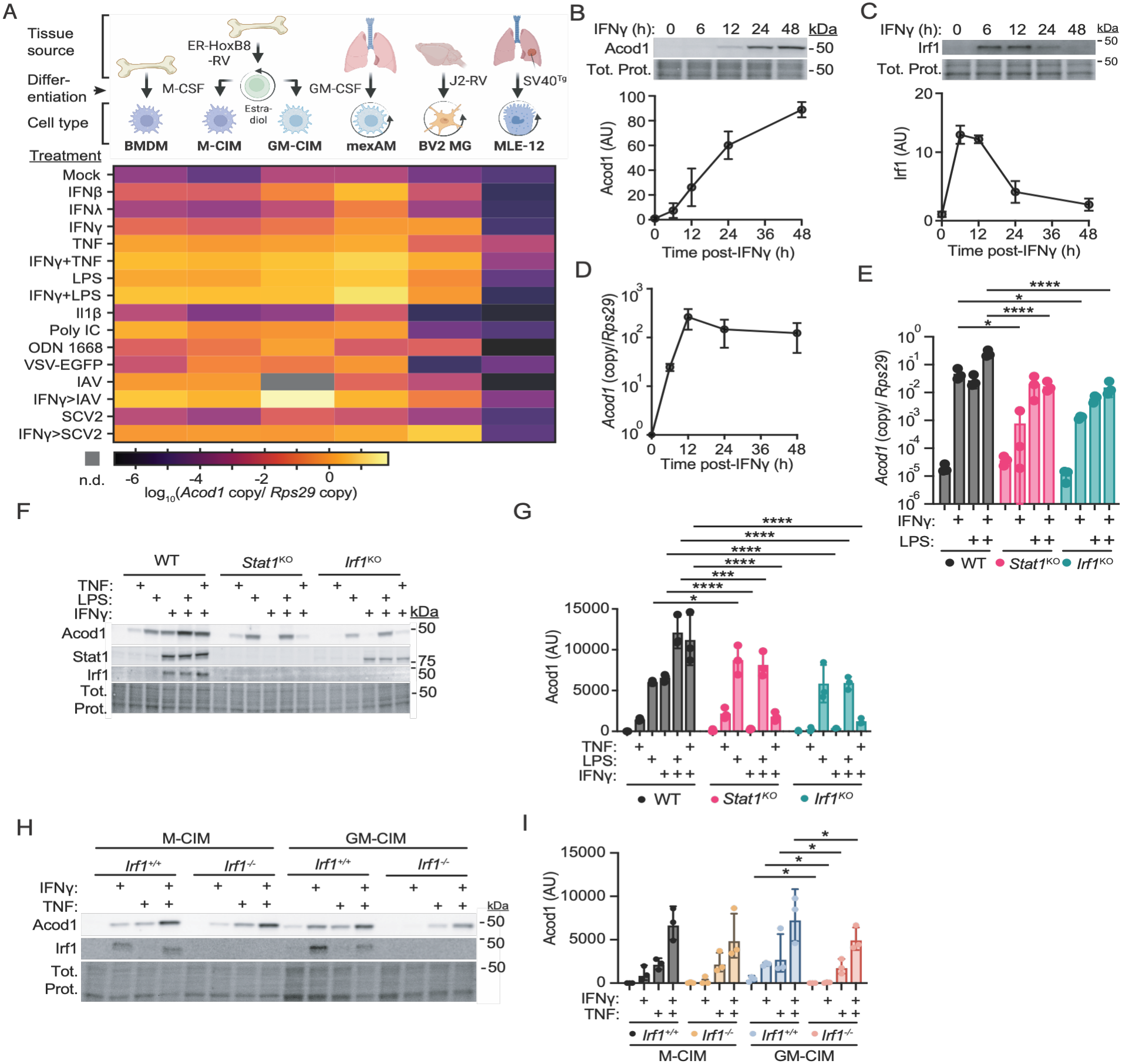
legend. IFNγ and TNF synergistically induce expression of *Acod1* in activated macrophages, and *Irf1* is necessary for activity of IFNγ and TNF in *Acod1* induction. **A)** *Acod1* expression by qPCR in the indicated cell types treated as indicated for 24 hours. **B-C)** Time-course analysis of Acod1 (B) and Irf1 (C) expression by quantitative fluorescent immunoblotting in BV2 cells stimulated with IFNγ at the indicated timepoints. D) *Acod1* expression by qPCR in BV2 cells for timepoint indicated. **E)** qPCR analysis of *Acod1* expression in wild-type (WT), *Irf1*^KO^, and *Stat1*^KO^ BV2 cells stimulated in indicated combinations. **F-G)** Representative immunoblot (F) of targets indicated and quantification of Acod1 (G) in BV2 cells of indicated genotype. **H-I)** Representative immunoblots (H) of targets indicated and quantification of Acod1 (I) in M-CSF- and GM-CSF-derived *Irf1^+/+^* and *Irf1^-/-^* CIM following indicated stimulation. Total protein (Tot. Prot.) for Acod1 blots shown in (F, H) and quantitation in (G, I); respective Tot. Prot. signal used in relevant target in (Fig. S1). Data represents mean from two (in A) or ± SD from three (in B-I) independent experiments. p-values: *, <0.05; **, < 0.01**; ***,** < 0.001**; ****,** < 0.0001; and ns, not significant by 2-way ANOVA in (E, G, and I) with Sidak’s multiple comparisons test for (G) and Dunnett’s multiple comparisons test (I).

IFNγ receptor ligation activates Stat1 to drive primary responses, including *Irf1* transcription, while Irf1 cooperates with Stat1 at interferon-stimulated promoters to enhance expression of interferon-stimulated genes (ISGs) (11). To assess the relative role of *Irf1* or *Stat1*, we generated BV2 knockout (KO) cells and measured *Acod1* transcription following IFNγ and LPS stimulation. While *Acod1* expression in response to IFNγ alone and in synergy with LPS was markedly reduced in both *Stat1*- and *Irf1*-knockout (KO) BV2 cells, LPS-induced effects were independent of these transcription factors (**Fig. 1E**). Acod1 protein level was also unchanged in *Stat1*^KO^ and *Irf1*^KO^ cells following TNF or LPS stimulation, but responses to IFNγ were significantly decreased in both KO lines (**Fig. 1F-G**, **S1B-C**). Acod1 was robustly induced in M-CIM and GM-CIM, while *Irf1* was specifically required for Acod1 induction by IFNγ and in synergy with TNF in GM-CIM (**Fig. 1H-I**). However, LPS induction of Acod1 was independent of Irf1 in CIMs (**Fig. S1D-E**). Therefore, Irf1 mediates IFNγ activity in Acod1 induction, and is largely dispensable for LPS-induced activity.

### Endogenous TNF is required for sustained *Acod1* induction in response to IFNγ

IFNγ primes both mouse and human macrophages for enhanced TNF production following LPS stimulation (27). BV2 cells constitutively release TNF which cooperates with IFNγ to promote inducible nitric oxide (NO) production (28). We therefore evaluated the role of endogenous TNF in the regulation of Acod1. Antibody neutralization of TNF, or genetic deletion of the *Tnf* gene, markedly decreased IFNγ-induced Acod1 expression (**Fig. 2A-D**). In contrast, LPS-induced Acod1 was independent of *Tnf*. Addition of recombinant TNF complemented *Tnf*^KO^ cells in response to IFNγ but did not restore expression in *Irf1*^KO^ or *Stat1*^KO^ cells (**Fig. 2C-D** and see Fig. 1E-F). Acod1 expression was similarly reduced by TNF neutralization in M-CIMs and GM-CIMs treated with IFNγ, with partial additive effects seen in *Irf1* deficiency **(Fig. 2E, F**), indicating endogenous TNF contributes to Acod1 induction in response to IFNγ. Since TNF cooperated with and may be induced by IFNγ, we next determined whether TNF was active in the initiation phase (“early”, around when Irf1 expression peaked), or in the sustained maintenance of IFNγ-induced cellular responses (“late”, after the Irf1 peak). Acod1 expression was diminished at both 8 h and 24 h, indicating TNF cooperates with IFNγ at both early and late phases of induction (**Fig. 2G, H**). Additionally, Irf1 levels were also partially diminished in *Tnf*^KO^ cells, indicating feedback occurred between TNF and Irf1 during IFNγ responses. To evaluate TNF production after IFNγ, with LPS serving as a robust positive control for secretion and *Tnf*^KO^ cells as a control for assay specificity, we measured TNF in supernatants of WT, *Stat1*^KO^, *Irf1*^KO^ and *Acod1*^KO^ BV2 cells. IFNγ did not induce TNF above the limit of detection in this assay, but robustly synergized with LPS as previously reported (29) (**Fig. 2I**). TNF production was decreased to varying extents following LPS or LPS and IFNγ treatment in *Stat1*^KO^, *Irf1*^KO^, and *Acod1*^KO^ BV2 cells (**Fig. 2I**). Together, these findings highlight the essentiality of Irf1 in the induction of Acod1 with IFNγ, a cooperative role for TNF alongside Irf1, and the dispensability of these factors in LPS induction of Acod1. As IFNγ signals primarily through the Stat1–Irf1 axis, while TNF activates NF-κB signaling (11, 30), we chose to use IFNγ and TNF as stimuli to further dissect the molecular mechanisms underlying cytokine-mediated Acod1 regulation.

**Fig. 2.**
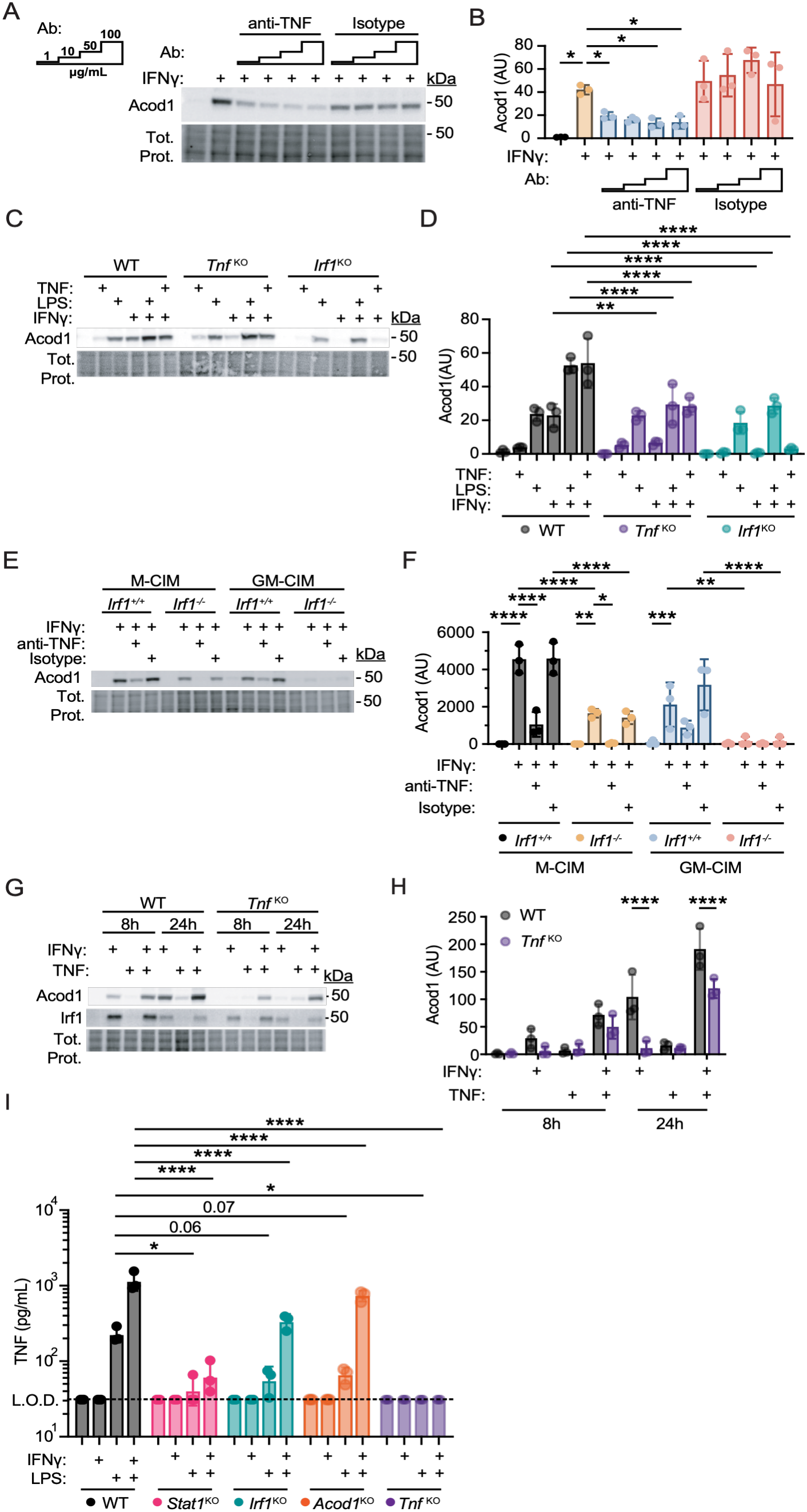
legend. TNF contributes to Acod1 induction in response to IFNγ. **A)** Immunoblot for Acod1 in IFNγ-treated WT BV2 cells treated with antibody and dose indicated. **B)** Quantification (A). **C)** Immunoblot for Acod1 expression BV2 cells of in genotype and with treatment indicated. **D)** Quantification (C). **E)** Immunoblot of Acod1 in IFNγ-treated M-CIM or GM-CIM from mice of genotype indicated treated with antibody indicated. **F)** Quantification (E). **G)** Immunoblot for Acod1 in WT or *Tnf*^KO^ treated as indicated for 8 or 24h. **H)** Quantification (G). **I)** ELISA-for TNF secretion in supernatant of BV2 of genotype indicated treated as indicated. Data represents mean ±SD from three independent experiments, each dot an independent experiment (in A-I). p-values: *, <0.05; **, < 0.01**; ***,** < 0.001**; ****,** < 0.0001; by one-way ANOVA with Sidak’s multiple comparisons test (B), 2-way ANOVA (C-I) with Dunnett’s multiple comparisons test for (C and I) and Tukey’s multiple comparisons test (F and H).

### Combinatorial CRISPR-based gene perturbations reveal Stat1-dependent and Irf1-dependent regulation of *Acod1* induction

Given the role of Stat1 and Irf1 in regulating Acod1, and the well-described dependence of Irf1 on Stat1, we combined CRISPR activation (XPRa) on specific KO backgrounds to conduct genetic epistasis experiments (simplified schematic shown in **Fig. 3A**; sgRNA target sites are shown in **Fig. S2A**). For example, in this combinatorial system, direct activation of *Irf1* or *Acod1* in *Stat1*^KO^ cells can be evaluated for sufficiency in recovering *Acod1* expression. After validating XPRa activity at the CD4 locus in each parental line (**Fig. S2B**), we determined the dynamic range of XPRa activity in Acod1 induction in combination with exogenous IFNγ and TNF stimulation. *Acod1*^XPRa^ was sufficient to induce Acod1 expression on its own, and activity was further enhanced by cytokine stimulation (**Fig. 3B-C**). This provided a robust system to genetically probe the relative contributions of Stat1 and Irf1 in Acod1 induction with IFNγ. Although *Irf1^XPRa^* and *Acod1^XPRa^* both induced Acod1 on their own, *Stat1* was essential for the additive effects of IFNγ on Acod1 expression at both the protein and transcript levels, indicating that Irf1 alone cannot compensate for the loss of Stat1 signaling (**Fig. 3E-G**; data and all combinations summarized in **Fig. S2C**). In contrast, *Acod1^XPRa^* and IFNγ showed mild additive effects in *Irf1^KO^* cells, indicating that XPRa activity can compensate for the loss of Irf1, and that Stat1 exhibits direct or indirect Irf1-independent activity in this context (**Fig. 3D-F**). Therefore, while Irf1 is essential for Acod1 expression in response to IFNγ, it does not fully recapitulate the activity of Stat1 in this response.

**Fig. 3.**
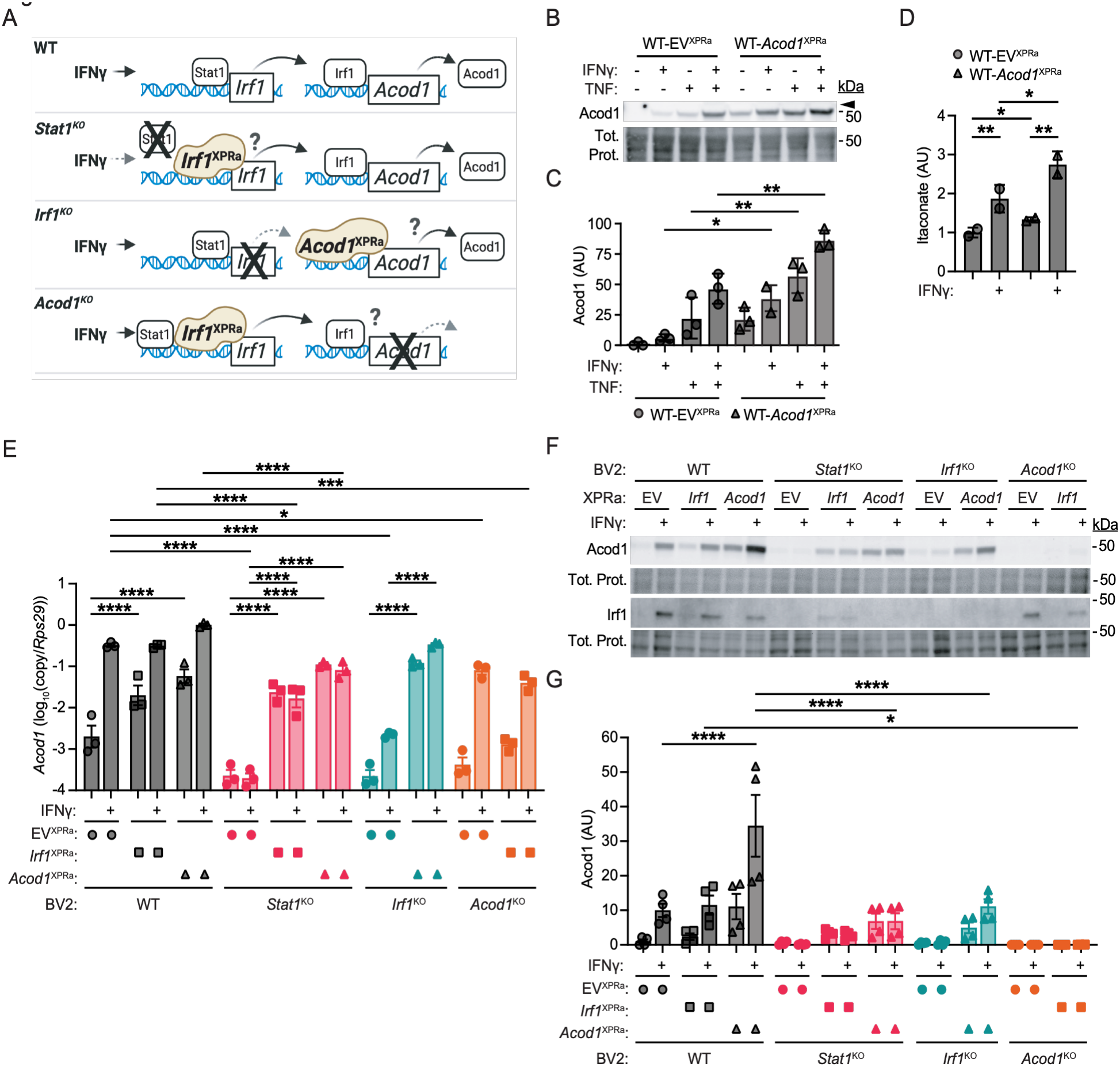
legend. Combinatorial CRISPR activation of *Irf1* and *Acod1* with KO reveals epistatic regulation underlying IFNγ induction of Acod1. **A)** Simplified schematic of combinatorial XPRa and KO epistasis approach. **B)** Immunoblot Acod1 with empty vector (EV) or *Acod1*^XPRa^ on WT background in BV2 cells treated as indicated. **C)** Quantification of (B). **D)** ITA levels in XPRa cells treated as indicated. E) *Acod1* expression by qPCR of XPRa expressing cell lines on KO background indicated treated with IFNγ. **F)** Immunoblot of Acod1 in XPRa expressing cell lines on WT or KO background indicated treated with IFNγ. **G)** Quantitation of (F). Arrowhead in (B) indicates artifact in the first lane. Data represent mean ±SD from three (in C, E), two (in D), or four (in G) independent experiments. p-values: *, < 0.05; **, < 0.01; ***, < 0.001; ****, <0.0001; by 2-way ANOVA with Sidak’s multiple comparisons test (in C, E, and G) or uncorrected Fisher’s LSD (in D).

### NF-*κ*B and Irf1 cooperate in regulation of *Acod1* in response to IFNγ and TNF

IFNγ and TNF synergistically induce immune-regulatory genes, including *Nos2* via *Irf1* and *NF-κB* (28, 31). NF-κB may also promote *Acod1* expression by facilitating chromatin accessibility, as supported by previous studies (32). Based on this, and our results showing Irf1-independent factors may sustain Acod1 expression in different contexts (**Fig. 1B**, **2E-F**, and **3D-F**), we sought to determine the cis-regulatory elements that control IFNγ- and TNF-mediated induction of *Acod1*. We generated a lentiviral vector containing a constitutive MSCV retroviral promoter, the proximal -341 bp region of the murine *Acod1* promoter (p.*Acod1*(-341)), or various mutated constructs, upstream of the mKate2 fluorescent reporter protein (**Fig. 4A**). We focused on this noncoding region as it appears highly conserved across mammals (not shown) and multiple transcription factor binding sites (TFBS) are predicted in this region. First, we compared BV2 cells transduced with MSCV, the p.*Acod1*(-341) reporter, or a promoter-less vector (ΔMSCV), and found robust inducible activity with IFNγ on its own and in combination with TNF for p.*Acod1*(-341), with minimal activity of TNF on its own (**Fig. 4B** and **S3A-B**). Similar to endogenous Acod1, induction of the transduced reporter by IFNγ required endogenous *Stat1*, *Irf1*, and *Tnf* in BV2 cells, with the proportion of positive cells reduced to levels similar to a minimal Acod1 promoter fragment (p.*Acod1*(min)) containing only the TATA box and 5’ UTR, designed as a second-generation minimal control promoter (**Fig. 4C**). As p.*Acod1*(-341) faithfully recapitulated endogenous Acod1 regulation with respect to these factors, we proceeded to generate truncation mutants and targeted deletions of predicted TFBS. We first leveraged an orthogonal transient expression system with human 293T cells, to test the sufficiency of Irf1 expression and TNF treatment for the promoter, as 293T cells exhibit minimal responses to IFNγ (33). Neither Irf1 expression nor TNF treatment on their own induced reporter expression above constitutive or basal expression (which we attributed to lentiviral promoter activity), but robustly induced levels in combination (**Fig. 4D-E**). Shorter regions more proximal to the TSS (-279, -225, and -139 (not shown)) were sufficient to confer Irf1+TNF-induced activity in 293Ts (**Fig. 4D-E**) and in stably transduced BV2 cells treated with IFNγ (**Fig. 4F**). Therefore, we proceeded to map regulatory sites in this proximal region by deleting multiple different predicted TFBS, including Spi-C (ΔSPIC), Fos/Jun (ΔAP1), NF-κB (ΔREL), and IRFs (ΔIRF). While the predicted Spi-C site was dispensable, deletion of AP1, REL, or IRF sites all significantly reduced reporter activity in both systems (**Fig. 4E-F**). Intriguingly, disruption of the predicted NF-κB (ΔREL) binding site disrupted activity on par with or exceeding the ΔIRF construct with these treatments. To directly test the role of NF-κB in Acod1 induction, we generated *p65*/*Rela*-deficient BV2 cells in heterozygous pools with two independent sgRNAs. Notably, these cells exhibited a viability defect on their own and in combination with IFNγ, with only ∼84% allele editing observed in selected cells (**Fig. 4G**). This is consistent with known cytoprotective activity of NF-κB in macrophages (34–36). Despite a viability defect in these cell lines, significant depletion of p65 protein was observed (**Fig. 4H-I**). Acod1 expression was significantly reduced in p65-deficient cells following both TNF and LPS stimulation, and minimal effects were observed on IFNγ-induced expression or synergy (**Fig. 4J-K**). While not complete, the efficacy of p65 depletion correlated with the magnitude of sgRNA effect on Acod1 induction, with sgRNA-1 showing greater efficacy for both (**Fig. 4H-K**). To corroborate these effects, we used the compound JSH-23, which suppresses NF-κB signaling by preventing its nuclear translocation (37). We first validated JSH-23 activity with an observed decrease in p65 nuclear translocation in response to TNF+LPS in BV2 cells (**Fig. S3C-D**). The inhibitor reduced Acod1 induction in TNF- and LPS-treated cells, without affecting IFNγ responses (**Fig. S3E-F**). The difference between *p65* depletion and JSH treatment compared to the strong effect of ΔREL in the reporter assay indicates that additional transcription factors may bind this promoter region and regulate IFNγ-induced *Acod1* expression, either independently of or in collaboration with p65. Together, these findings indicate that *Acod1* expression is regulated by the coordinated actions of multiple inflammatory signaling pathways with Stat1 and Irf1 cooperating downstream of IFNγ stimulation, with a role for endogenous TNF and contribution of NF-*κ*B and AP-1 regulatory sites further supporting *Acod1* promoter activity. Stat1 and Irf1 were dispensable for LPS induction, with a role for TNF and *Rela* in its activity.

**Fig. 4.**
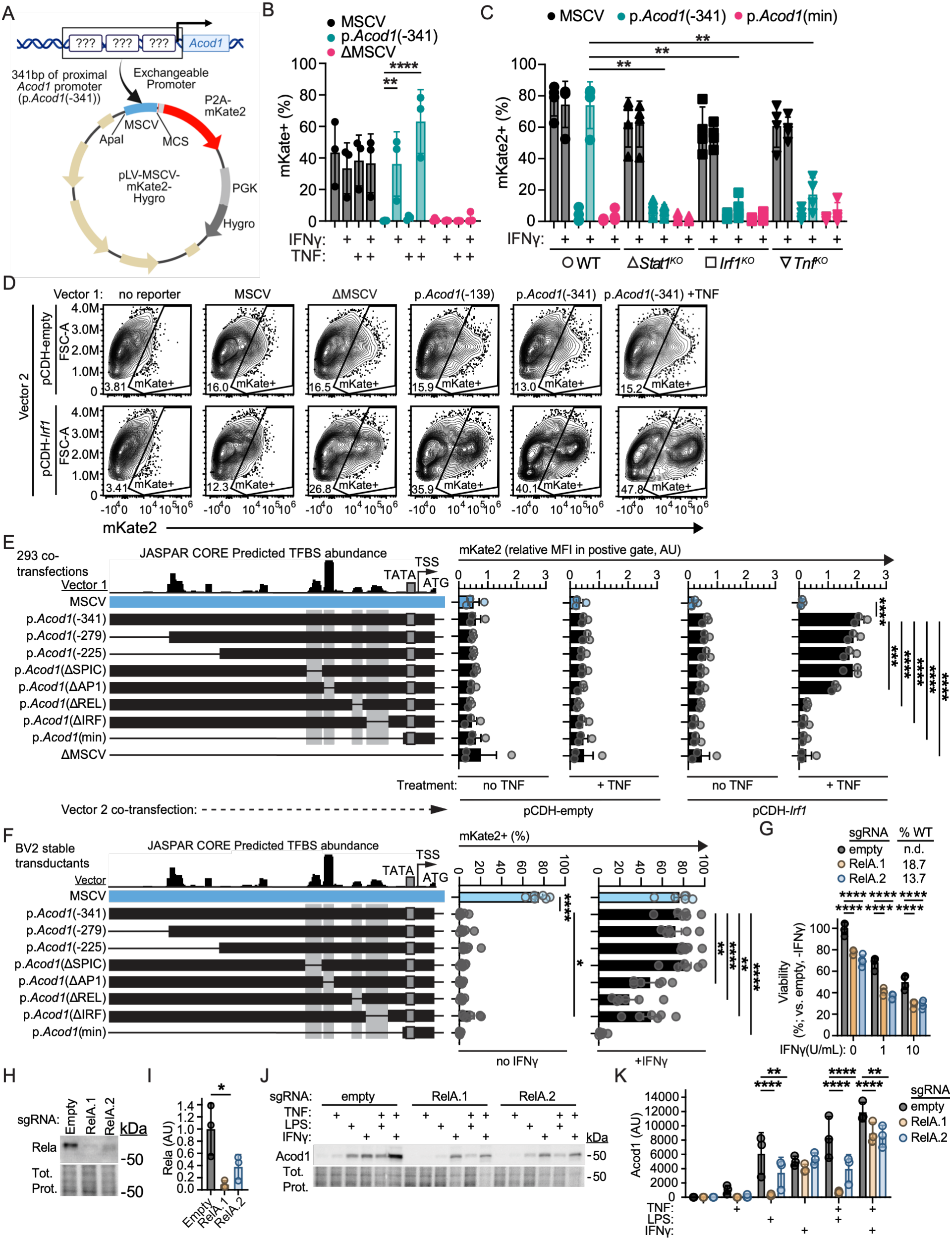
legend. NF-kB cooperates with Irf1 in regulation of *Acod1* in response to IFNγ and TNF. **A)** Reporter vector schematic. **B)** Activity of reporter indicated by flow cytometry in WT BV2 cells stably transduced and treated as indicated. **C)** BV2 cells of genotype indicated transduced with reporters and treated as indicated. **D)** Representative flow cytometry plots of 293T cells (co)transfected with reporter (Vector 1) or Irf1 expression (vector 2) and treated as indicated. **E)** Predicted TFBS abundance with representative predicted TFBS at deleted regions shown (e.g. SPIC, AP1, NFκB/REL, ISRE/IRF), and Acod1 promoter elements (TATA box (gray box); TSS, transcriptional start site; in the ATG, start codon) in the p.*Acod1*(-341) reporter (left). Corresponding activity by flow cytometry in 293T cell co-transfected with indicated reporter and empty vector or *mIrf1* expressing vector and treated as indicated (right). **F)** Activity in wild-type BV2 cells stably transduced with reporters and treated as indicated. **G)** Viability of cell line indicated treated with dose of IFNγ indicated. **H)** Immunoblot of Rela and in wild-type BV2/Cas9 cells stably expressing sgRNA and treated as indicated. **I)** Quantitation of (H). **J)** Immunoblot in BV2 cell lines treated as indicated. **K)** Quantitation of (J). Data represent mean ±SD. Each point represents an independent biological experiment. Adjusted p-values: *, <0.05, **, <0.01; ****, <0.0001; 2-way ANOVA, Dunnett’s multiple comparisons test vs. untreated for each cell line (B); vs. WT/Acod1(-341)p for each treatment (C); ordinary one-way ANOVA vs. Acod1(-341)p in (E, F), vs. Empty vector (I); two-way ANOVA with Sidak’s post-test (G, K).

### *Acod1* mediates *Irf1*-dependent ISG regulation

Having defined regulatory pathways involved in Acod1 regulation in response to key macrophage-activating stimuli, with a key role for Irf1, we next explored the possibility that Acod1 may mediate a subset of Irf1 responses to IFNγ. We first examined whether Acod1 deficiency affected genes and pathways regulated by Irf1, which cooperates with type I interferon signaling to protect against acute viral infection (38). *Irf1*^KO^ and *Acod1*^KO^ cells shared a set of 141 genes that were decreased relative to WT cells with IFNγ treatment (124 genes) or under basal conditions (17 genes) **(Fig. 5A-E).** This gene set significantly overlapped with type I IFN (T1IFN) and IFNγ responses (**Fig. 5F**). As Acod1 and ITA potentiate T1IFN signaling in response to LPS or poly(I:C) (39, 40), and ISGs in T1IFN and IFNγ pathways overlap (11), we sought to determine the role of T1IFN signaling in IFNγ responses and to extend our findings in BV2 cells to BMDM. Blockade of the T1IFN receptor with MAR1 in IFNγ-treated cells reduced basal and IFNγ-induced expression of *Mx1* as well as basal *Cxcl10* expression **(Fig. 5G-H).** We also observed a mild increase in *Acod1* induction following MAR1 and IFNγ treatment **(Fig. 5I).** To determine whether T1IFN mediated Acod1 expression at different phases of the IFNγ response, including potential washout effects, we treated BV2 cells with isotype or MAR1 prior to and following IFNγ treatment or added MAR1 only in the late phase after 12 h when Irf1 begins to decline (**Fig. 5J-L**). While IFNβ induced Acod1, and MAR1 significantly neutralized this effect, no difference was observed in IFNγ-treated cells whether MAR1 was added throughout or only in the late phase of treatment. While these results indicated that Acod1 potentiates a set of Irf1-regulated genes, this activity, including regulation of Acod1 itself, is largely T1IFN-independent.

**Fig. 5.**
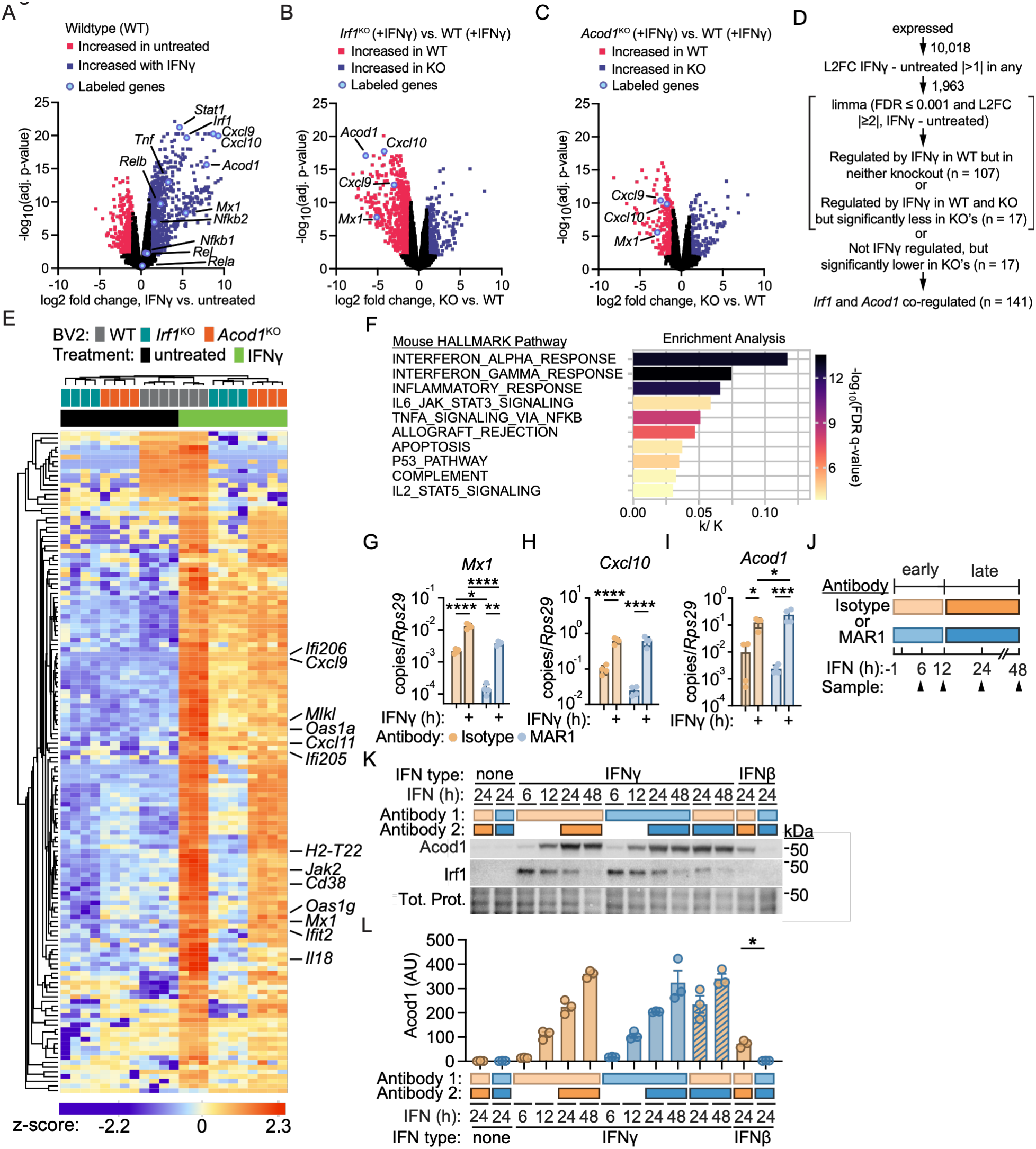
legend. *Acod1* mediates Irf1-dependent ISG regulation, independent of Type-I IFN signaling. **A)** Volcano plot of WT BV2 treated with IFNγ showing induced (blue, ISGs) and suppressed (pink) genes by RNA-seq. **B-C)** Volcano plots of *Irf1*^KO^ (B) or *Acod1*^KO^ (C) BV2 cells compared to WT cells treated with IFNγ. **D)** Definition of *Irf1* and *Acod1* co-regulated gene set. **E)** Heatmap of genes defined in (D). **F)** Enrichment analysis of co-regulated gene set. **G-I)** Expression of target indicated by qPCR in BMDM treated as indicated. Symbol key below (G) applies to (H-I). **J)** Schematic of antibody timing after IFN treatment. **K)** Immunoblot for targets indicated from WT BV2 cells treated with indicated antibody early (1) and late (2) relative to IFN treatment indicated. **L)** Quantitation of (K). Data mean ±SD from three independent experiments. Adjusted p-values: *, <0.05; **, <0.01; ***, <0.001; ****, <0.0001; by 2-way ANOVA with Fisher’s LSD (G-I); in (L) three comparisons were performed for different sets: 2-way ANOVA with Sidak’s post for MAR1 vs Iso at each timepoint 6h-48; 2-way ANOVA, Tukey’s post for Late vs early for MAR1 and vs Iso at 24 and 48; and, paired t-test, pairing by experiment for no IFN and for IFNβ with no post-test.

### *Acod1* is dispensable for protection against severe respiratory viruses in mice and confers select IFNγ-mediated antiviral roles in macrophages

As we established a key role for Stat1 and Irf1 in regulating *Acod1* induction in IFNγ-treated macrophages, we next sought to determine the functional role of Acod1 as a potential mediator of their activity in immunity. Mice lacking Stat1 are highly susceptible to viral infections, including to IAV (41) and SARS-CoV-2 (42), viruses that remain major global pathogens. During viral infection in mice, Irf1 is activated by interferons to induce a broad network of antiviral and inflammatory genes that restrict viral replication, though its role in respiratory infections is less widely reported (43, 44). Consistent with prior reports, *Stat1^-/-^* mice showed markedly reduced survival compared with wild-type controls following infection with the mouse-adapted IAV PR8 (IAV/PR8) strain **(Fig. 6A-B).** However, *Irf1^-/-^* or *Acod1^-/-^* germline-deficient mice survived at similar rates to their littermate controls after IAV, with no significant differences in disease progression, mortality, or viral burden **(Fig. 6C-H).** These findings in *Irf1^-/-^* mice are consistent with a previous report (45). Importantly, our experiments in *Acod1^-/-^* mice were performed after backcrossing from B6/N to B6/J background, and breeding in a heterozygous by heterozygous breeding scheme to rule out possible explanations for discrepant findings in the literature (17, 22). As with germline *Acod1-*deficient mice, myeloid-specific *Acod1-*deficient mice (*Acod1^ΔLysM^*) were indistinguishable from their control (*Acod1^f/f^*) littermates infected with PR8 (**Fig. 6I-J**). We next tested whether IFNγ conferred cell-intrinsic protection against IAV in macrophages, and observed decreased, rather than increased, viability of IFNγ-pretreated BV2 cells infected with IAV (**Fig. 6K**). Although a role for IFNγ signaling in protection against SARS-CoV-2 has been shown, we observed no difference in *Acod1^ΔLysM^* mice compared to their littermates after infection with MA10 (**Fig. 6L-N**). Together, these data indicate that *Irf1* and *Acod1* are dispensable in protection against severe respiratory infections and do not recapitulate the key antiviral role of *Stat1*.

**Fig. 6.**
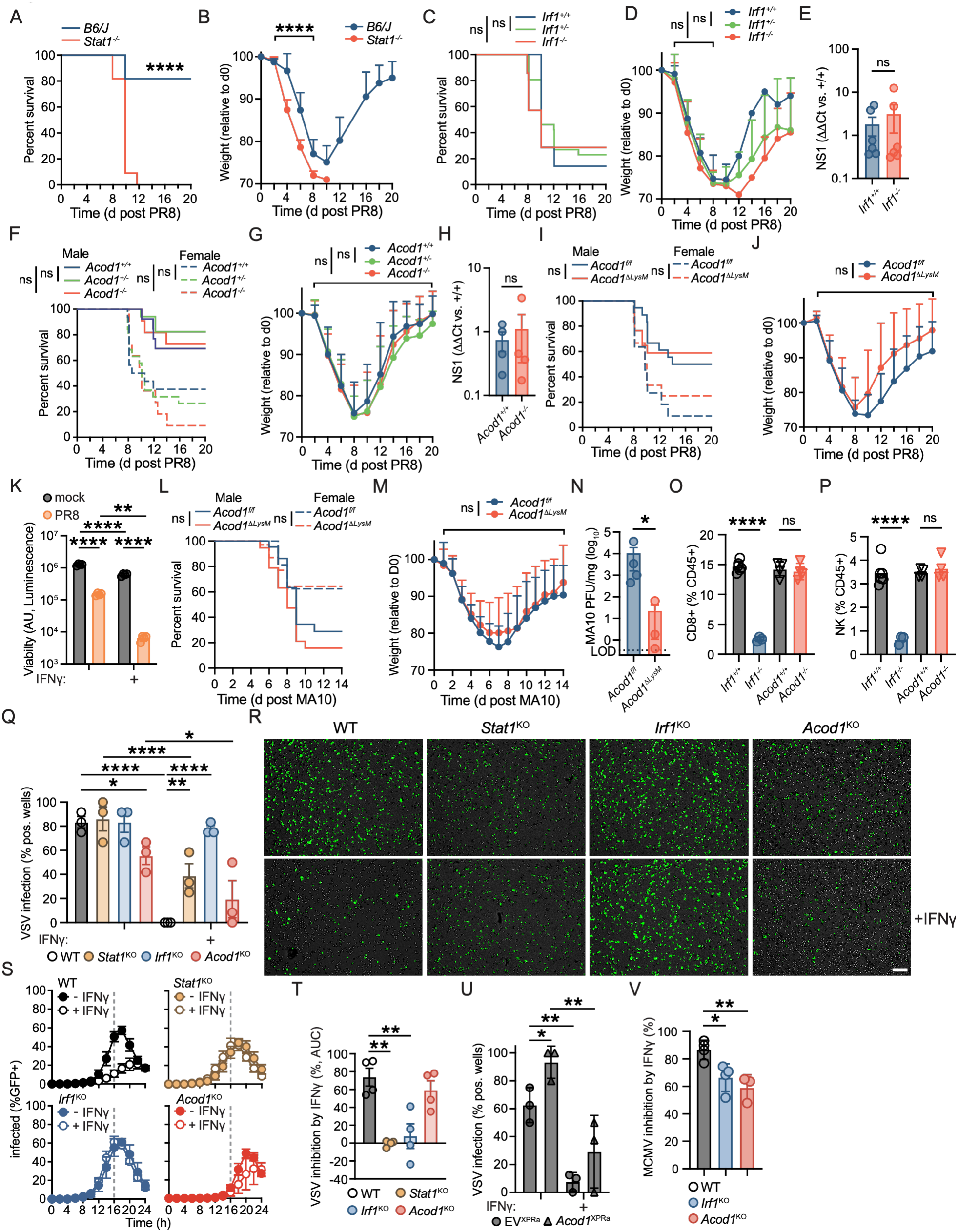
legend. Acod1 exerts select IRF-dependent activities of IFNγ. A-B) Survival (A) and wt loss (B) of C57BL/6 and *Stat1^-/^*^-^ mice with 5PFU PR8. **C-D)** Survival (C) and wt loss (D) of *Irf1^+/+^*, *Irf1^+/-^*, and *Irf1^-/-^* mice with 5PFU PR8, **E)** PR8 levels in lungs of mice by qPCR at d 6 post infection. **F-G)** Survival (F) and wt loss (G) of *Acod1^+/+^*, *Acod1^+/-^*, and *Acod1^-/-^* mice with 15PFU PR8. **H)** PR8 levels in lungs of mice by qPCR at d 6 post infection. **I-J)** Survival (I) and wt loss (J) of *Acod1^f/f^* and *Acod1^ΔLysM^* mice with 15PFU PR8. **K)** Viability of BV2 cells infected with PR8 after pre-treatment as indicated. **L-M)** Survival (L) and wt loss (M) of *Acod1^f/f^* and *Acod1^ΔLysM^* mice with 8e4PFU SARS-CoV-2 (MA10). **N)** Replication of MA10 from lungs of mice indicated by plaque assay at d 7 post infection. **O-P)** Proportion of CD8+ T-cells (O) or NK cells (P) from spleens of mice indicated by flow cytometry. **Q)** Infectivity of VSV-GFP in BV2 cell lines of genotype indicated by percent positive wells with 3×TCID_50_ with or without IFNγ pre-treatment. **R-T)** Infectivity of VSV-GFP by live cell imaging of BV2 cell lines of genotype indicated with 860×TCID_50_ with or without IFNγ pre-treatment. Time point shown in (R) indicated by gray dashed line in (S), and curves quantified in (T) as percent inhibition of AUC by IFNγ compared to untreated. **U)** Infectivity of VSV-GFP in BV2 cell lines of genotype indicated by percent positive wells with 3×TCID_50_ with or without IFNγ pre-treatment. **V)** Infectivity of MCMV-GFP in BV2 cell lines of genotype indicated by flow cytometry, shown as percent reduction by pre-treatment with IFNγ compared to untreated. Data from B6/J (7M, 4F) and *Stat1*^-/-^ (7M, 4F) from a single replicate in (A, B); from *Irf1^+/+^* (4M, 3F), *Irf1^+/-^* (12M, 14F), *Irf1^-/-^* (1M, 6F) from two replicates in (C, D); from *Acod1^+/+^* (13M, 16F), *Acod1^+/-^* (19M, 17F) and *Acod1^-/-^* (11M, 11F) from six replicates in (F, G); from *Acod1^f/f^* (18M, 11F) and *Acod1^ΔLysM^* (17M, 12F) from 4 replicates in (I, J); from *Acod1^f/f^* (22M, 16F) and *Acod1^ΔLysM^* (19M, 20F) from 6 replicates in (L, M); mean +SD in (B, D, G, J, M) for all M and F mice in corresponding survival curves; mean ±SD (E, H, K, N-Q, T-V) from one experiment in (N), two independent experiments in (E, H, O-P), each dot an individual mouse; from one experiment in (K) each dot a technical replicate, and three to four independent experiments in (Q, T, U, V), each dot an experiment. Adjusted p-values *, <0.05, **, <0.01; ****, <0.0001; by Log-rank (Mantel Cox) test for survival in (A, C, F, I); for weight loss, mixed-effects model (REML) was used with genotype and day as fixed effects and individual mouse as a random effect, with the Geisser–Greenhouse correction. ns, for *Irf1* in (D) and *Acod1* in (G) germline, indicates not significant at every day for +/- and -/- vs +/+ comparisons with Šídák’s posttest in (B, J, M), and Dunnett’s for each genotype vs +/+ control in (D, G). Line above the points indicate those included in testing where at least 40% of mice survived; day 1 not included as invariant at 100% in all. For *Stat1* in (B) and *Irf1* in (D), recovery phase was excluded for wt loss as <50% average survival would bias for resistant surviving mice in this phase. Other tests include lognormal Welch’s T-test in (N), 1-way ANOVA with Šídák’s posttest in (O-P), with Dunnet’s in (T), and with Tukey’s in (V), 2-way ANOVA with Tukey’s post-test in (Q). Scale bar in (R) 200 μm.

We also considered whether Acod1 mediated the previously described activities of Irf1 in developmental immune homeostasis in mice, which is associated with a defect in stromal IL-15 production (46–48). We quantified natural killer (NK) cells and CD8⁺ T-cells in naïve *Irf1^-/-^* and *Acod1^-/-^* mice. While *Irf1^-/-^* mice exhibited significantly reduced NK cell and CD8⁺ T-cell populations as reported, no differences were observed in these populations in spleens of *Acod1^-/-^* mice compared to their wild-type controls (**Fig. 6O-P**). In sum, we do not find clear physiological correlates between Stat1, Irf1, or Acod1 in the above-tested phenotypes, though we cannot rule out redundant or net-neutral phenotypes given the broad immune regulatory roles of Irf1 and Acod1. Additionally, we infer that the degree of CD8⁺ T-cell and NK cell deficiency observed in spleens of *Irf1^-/-^* mice does not alter their susceptibility to IAV.

Considering these in vivo findings, since Irf1 exhibits potent cell-intrinsic antiviral activity against diverse viruses (49, 50), we further sought to evaluate whether Acod1 might confer antiviral effector activities in macrophages using model RNA and DNA viruses. IFNγ suppresses VSV replication through Stat1-dependent signaling in neurons (51), and fibroblasts from Irf1-deficient patients show impaired restriction of VSV by IFNγ (52). IFNγ restricts murine cytomegalovirus (MCMV) replication in macrophages via a *Stat1*-dependent and *Ifnar1*-independent mechanism (53). Additionally, type I IFN and IFNγ play non-redundant roles in restriction of MCMV in mice (54), and Irf1 is required for effective control of MCMV (46, 55). Under basal conditions, we observed no difference in the infectivity of a GFP-expressing VSV in *Stat1*^KO^ or *Irf1*^KO^ BV2 cells, compared to WT cells, while *Acod1*^KO^ cells showed partial resistance to ∼3×TCID_50_ dose of virus (**Fig. 6Q**). Treatment with a non-toxic dose of IFNγ resulted in complete inhibition of infectivity in WT cells, with significantly abrogated responses in *Stat1*^KO^ and *Irf1*^KO^ cells, and an intermediate effect in *Acod1*^KO^ cells. Given the partial activity observed in the infectivity assay, we performed live-cell imaging at ∼800×TCID_50_ dose of virus to assess the kinetics of viral infectivity*. Acod1*^KO^ cells exhibited delayed infectivity with intermediate resistance to IFNγ as shown by percent inhibition relative to untreated cells (**Fig. 6R-T**, **Movie S1-S4**). Consistent with a pro-viral role of *Acod1* in VSV infectivity, *Acod1*^XPRa^ cells exhibited a higher infectivity rate compared to empty vector controls, which could be partially suppressed by IFNγ (**Fig. 6U**). We also tested the role of Irf1 and Acod1 in control of MCMV. Here we found that *Acod1*^KO^ cells showed a partial defect in restricting MCMV infectivity in response to IFNγ, phenocopying *Irf1*^KO^ cells (**Fig. 6V**). Together, these results indicate that while germline *Irf1* and *Acod1*, as well as myeloid-specific *Acod1,* are largely dispensable for protection against severe respiratory viruses in vivo, these factors play select antiviral activities in vitro. Acod1 exhibited both pro- and anti-viral effects on VSV, with only the latter being shared with Irf1.

### Human and murine Acod1 differ in their regulation by IFNγ

As we defined the determinants of Acod1 regulation and antiviral activities in mouse macrophages and the murine host, we next sought to determine the implications of these findings for human immunity. Recessive mutations in *IRF1* were recently identified as underlying susceptibility to severe mycobacterial infections, with defects in VSV control, and otherwise largely intact antiviral responses in cells from patients (52). While mice with *Acod1* deficiency are markedly more susceptible to Mtb (22), and the role of Acod1 and ITA has been studied extensively in human cell models and murine models, no disease-associated mutations in *ACOD1* have been described for Mtb or any other disease. While highly conserved, in comparing species, purified human ACOD1 exhibits significantly lower enzymatic activity compared to other mammalian forms (56–58). ITA levels are also noted to be reduced in human compared to murine macrophages (59, 60), though the relative contribution of enzymatic differences compared to other potential reasons such as expression levels has not been defined. Sequence alignment of select rodent and primate *Acod1* promoters in the region identified for murine activity showed overall conservation with several differences in predicted TFBS (**Fig. 7A**). While previous studies have indicated IRF1 plays a role in *ACOD1* expression and human macrophage function in different contexts (7, 61), we noted that the 3’ GAAA sequence at the predicted IRF1-binding site, a motif shown to be most critical for IRF1 binding (62), contained GAAG in the human reference genome. This A to G was not present in gorilla or chimpanzee reference genomes, but was present in all extant humans and available hominid genomes, with the exception of the sequence of a single heterozygous individual deposited in gnomAD (13-76948450-G-A; AF 0.000001158; v4.1.2), with no further instances observed in the All of Us (CDRv8) database (**Fig. 7B**). Swapping the human ISRE or the single A>G mutation in the murine *Acod1* reporter abolished responses to IFNγ in BV2 cells (**Fig. 7C**). Importantly, swapping the murine sequences into the human reporter was insufficient to restore expression, suggesting additional human-specific sequences contribute to the diminished activity (**Fig. 7C**). This loss of activity was not specific to BV2 cells, IFNγ response, or Irf1/IRF1 form, as similar findings were observed in the orthogonal 293T system transfected with either murine Irf1 or human IRF1 and treated with TNF (**Fig. 7D**). To compare directly, we generated human PBMC- or murine bone marrow-derived macrophages, differentiated with species-cognate M-CSF and treated with cognate IFNγ at saturating doses as determined by immunoblotting (data not shown). Both macrophage types significantly induced genes in the HALLMARK_INTERFERON_GAMMA_RESPONSE pathway (NES 3.16, FDR 1.1e-38) or the mouse orthology-mapped set (NES 3.32, FDR 1.21e-55), for human and mouse, respectively, with overlapping canonical genes such as Irf1 and Cxcl9 induced in both types (**Fig. 7E-F**). Although *ACOD1* was induced to some degree in human macrophages, overall lower ISG responses were observed than in mouse macrophages, with the relative decrease in magnitude of activity in ACOD1 in human macrophages being more pronounced than for these other ISGs (**Fig. 7F**). Additionally, T1IFN-associated genes *MX1* and *ISG15* were less robustly induced in human cells. The decrease in *ACOD1* and ISG expression corresponded to markedly lower ITA production in human macrophages compared to their murine counterparts after IFNγ (**Fig. 7G**). Therefore, humans exhibit evolutionarily divergent ACOD1 promoter differences that are functionally associated with diminished reporter induction, ISG expression, and ITA production in response to IFNγ in macrophages.

**Fig. 7.**
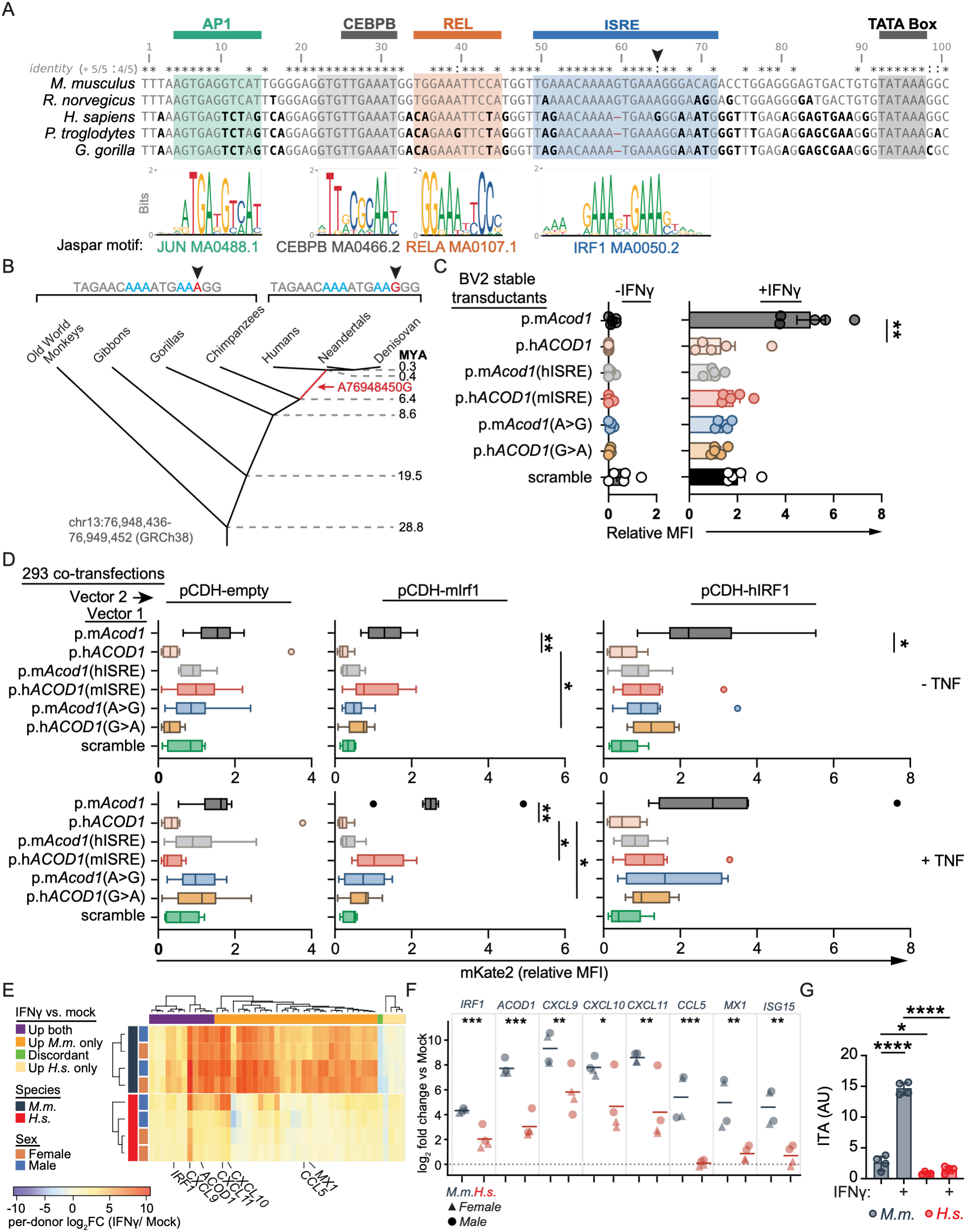
legend. Human *ACOD1* promoter activity, expression, and ITA production are less robust compared to mouse. **A)** Multiple sequence alignment of *ACOD1* promoter from human, mouse and related species showing predicted TFBS. **B)** Phylogenetic estimates of simian and hominid species indicating divergence of hominid specific AA<u>G</u> at the predicted Irf1 motif in humans. **C-D)** *ACOD1* reporter expression in BV2 microglial cells stably expressing the construct indicated and treated with or without IFNγ (C), or in 293T co-transfected with the indicated reporter construct (Vector 1) and control, *Irf1*, or *Irf1* expression vector as indicated with or without TNF (D). **E)** Heatmap of genes regulated by mouse and/or human macrophages after IFNγ by RNA-seq. **F)** Expression of select genes from (E). **G)** ITA levels in mice or human macrophages treated as indicated. AU, relative to *H.s.* without IFNγ. Arrowhead in (A) and (B) indicates A to G difference in humans. Data in (C) are mean ±SD, each dot independent experiment; in (D) Tukey plots with outlier points shown from five to eight independent experiments; in (F) are mean with individual donors show; in (G) are mean ±SD; each dot is an independent donor, data from 2 independent experiments. p-values: *, <0.05; **, <0.01; ****, <0.0001, by Friedman nonparametric test with Dunnett’s multiple comparisons test in (C), by mixed effects analysis with Dunnett’s multiple comparisons test in (D), by BH-adjusted p-values from a limma moderated t-test of mouse vs human per-donor log2FC in (F), and by Uncorrected Fisher’s LSD in (G).

## DISCUSSION

Defining how Acod1 is regulated is key to understanding its role in immunity. Here we provide a detailed mechanistic understanding of factors that regulate Acod1 in the context of the key macrophage activator LPS and the potent synergistic stimulator IFNγ. Irf1 is essential for IFNγ-induced Acod1 in murine macrophages, while TNF plays a potentiating role, with NF-*κ*B and AP1 sites contributing to promoter activity. Using an XPRa system, we demonstrated that Stat1 plays a non-redundant but cooperative role with Irf1. In antiviral immunity, Acod1 was dispensable for protection against severe respiratory viral infection in mice and did not recapitulate phenotypes mediated by Irf1 or Stat1. In human macrophages, ACOD1 and ITA were less robustly induced in response to IFNγ, indicating there are likely species-specific differences in ACOD1-associated immune responses.

While multiple previous studies identified Irf1 as a regulator of Acod1 (7, 8, 10, 63), its role in response to IFNγ and other activating conditions remained unclear. Our findings confirmed IFNγ and TNF synergize to induce Acod1 as shown (5), and that endogenous TNF also potentiates IFNγ induction. Consistent with this model, Irf1 is required for TNF production in response to IFNγ (64). While Irf1 was required for IFNγ activity, we found it was dispensable for LPS responses. Autocrine T1IFN is required for maximal induction of Acod1 by LPS (65). However, in the setting of TFEB-induced Acod1, Ifnar1 deficiency leads to increased Acod1 expression (9). Here, we showed that IFNAR signaling is dispensable for induction of Acod1 and other ISGs in response to IFNγ. LPS also induces NF-*κ*B binding to the Acod1 promoter independently of Irf3, though Irf3 is required for maximal expression, highlighting its licensing role (26, 32). While that study indicated LPS requires Trif and Irf3 signaling for Acod1, our reanalysis of an independent dataset indicated Myd88, downstream of TLR signaling, is also required for Acod1 induction (25). Therefore, the relative role of NF-*κ*B and other pathways upstream of Acod1 induction requires further study. Our XPRa results indicated Irf1 may play a similar licensing role with Stat1 in response to IFNγ. NF-*κ*B or AP1, induced by TNF or other stimuli, may potentiate this activity at the Acod1 promoter. While our reporter data suggested an NF-*κ*B binding site, Rela was dispensable in IFNγ responses as shown by genetic and chemical inhibition. Given the prior study showing Rela is required for Acod1 induction in fibroblasts, this requirement may be cell-type specific (12). Acod1 production of ITA leads to release of mtDNA and RNA to potentiate innate sensing, as shown in the context of LPS responses (39). Additionally, ITA potentiates IFNβ expression in response to poly(I:C) via peroxiredoxin inhibition and reactive oxygen species production (40). These pathways may also contribute to ISGs, and potentially NF-*κ*B activation downstream of IFNγ-induced Acod1. Given these previous findings, it will be important to determine whether Irf3 also contributes to IFNγ responses. Cooperation of multiple immune signals may allow macrophages to integrate signals from different inflammatory pathways and fine-tune ITA production during immune activation, further positioning Acod1 as a model gene for the study of immune gene regulation.

The role of Acod1, ITA, and its analogs in viral infections is complex. The Acod1/ITA pathway promotes infection with VSV and IAV by altering Rab GTPase-dependent vesicular trafficking (16). As a pro-viral factor, Acod1 was also recently shown in a CRISPR screen for factors required for murine hepatitis virus infection (66). While our findings support a pro-viral role of Acod1 in VSV infection, we also observed a subtle decrease in IFNγ-mediated restriction, which does not recapitulate the moderate to robust defect observed in Irf1- and Stat1-deficient cells, indicating competing mechanisms for Acod1. With respect to antiviral properties, 4-OI inhibits influenza replication via post-translational modifications in the Crm1 nuclear export factor (24). Further, 4-OI inhibits SARS-CoV-2 (23) via Nrf2 targeting. While citraconate, another ITA isomer that retains robust Nrf2 alkylation activity, can inhibit IAV replication in epithelial cells (67), this effect was not observed for hMPV (21). It is likely that endogenous ITA generated by Acod1 and exogenously introduced ITA analogs confer different properties, as was shown for immunomodulatory properties (68). In vivo, infection with 1e5 or 1e6 TCID50 of IAV/H1N1 (CA/04/09) was not affected by germline loss of Acod1 (22). Subsequently, a study with this same virus isolate at 5e5 FFU on the same B6N background strain demonstrated significantly increased mortality in female *Acod1^-/-^* mice (17). These authors also demonstrated an ITA analog, dimethyl itaconate, protects B6/J mice against the PR8 strain of IAV (17). We found no difference in survival of *Acod1^-/-^* mice crossed to the B6/J background infected with PR8. Additionally, though myeloid-specific Acod1-deficient mice are markedly susceptible to Mtb (22), we found no difference in their susceptibility to PR8. We also found no sex-specific differences in either strain, and we bred our mice in a heterozygous-by-heterozygous scheme. Thus, viral stock differences or other epigenetic or environmental factors may contribute to the observed discrepancies for the in vivo role of Acod1 in IAV susceptibility. Together, these findings suggest that although Acod1 is transcriptionally positioned downstream of the IFNγ-Stat1-Irf1 pathway and contributes to specific IFNγ-responsive gene programs, its induction is not essential for antiviral protection in these in vivo infection models. Additional IFNγ- and Irf1-regulated genes cooperate with or antagonize Acod1 in cell-intrinsic immunity, as was shown in *Legionella* restriction (69), or is the case for iNOS in Acod1 inhibition (70). Recent studies highlight the role of IFNγ-induced ACOD1 limiting colitis (71), or impairing parasite clearance during *Plasmodium* infection (72), though the role of Irf1 in these contexts remains to be determined. Overall, our findings support a context-dependent role for Acod1 in the host inflammatory response as opposed to acting solely as an antiviral factor.

Evolutionarily, Acod1 has acquired species-specific activity levels. The substantially lower enzymatic activity in human ACOD1 compared to its murine counterpart exemplifies this concept, while our findings in the regulatory differences suggest evolutionary pressure may have driven differences at the transcriptional regulatory level as well. Species-specific differences in Nos2 regulation may also influence Acod1 function in macrophages (73), as IFNγ strongly induces Nos2 in mouse but not human macrophages (73). Nos2 restricts itaconate accumulation via NO (74), or directly inhibits Acod1 enzymatic activity independently of NO (70). Thus, Nos2 is unlikely to explain species-specific differences in *Acod1* transcription but may further limit itaconate production in mice, potentially serving as a compensatory mechanism to balance inflammatory responses. Our finding that ISGs are lower in murine *Acod1*^KO^ cells could be consistent with the lower ISGs observed in human macrophages in keeping with diminished ACOD1 activity. Importantly, other studies have detected robust induction of ACOD1 in human cells, for example in monocytes infected with hMPV via T1IFN (21), or in macrophages infected with IAV via unknown pathways (17). Therefore, the decreased induction we found associated with the human IRF1-binding site may have significance in immune responses mediated by IFNγ more than in other contexts.

Limitations of our study include a focus on the genetic regulation of Acod1 and antiviral responses, where future studies may explore metabolic effects, including human cells. Additionally, epigenetic regulation of Acod1 in different contexts remains an area for further exploration. Our promoter mutation analysis was based on predicted TFBS, while saturation mutagenesis or tiling approaches may identify additional regulatory regions. An important limitation of our study is that the differences in Acod1-mediated antiviral responses between mice and humans are not fully understood. Differences in ACOD1 promoter architecture, transcription factor activity, and metabolic regulation may contribute to species-specific responses. Further comparative studies are needed to understand how Acod1-mediated antiviral pathways have evolved and how these differences influence host defense against viral infections.

Taken together, our findings establish Acod1 as an integral target of inflammatory transcriptional signaling with Irf1 as a key regulator of Acod1 induction in IFNγ-stimulated macrophages. We further define context-dependent roles of Acod1 during viral infection and identify species-specific differences in its regulation and activity. These findings have implications for understanding potential disease-associated variants in ACOD1 regulatory factors or non-coding regions, and for therapeutic immune modulation via precise manipulation of ACOD1 activity.

## MATERIALS AND METHODS

### Human subjects research

Studies in human PBMCs were performed on deidentified residual samples from healthy volunteer platelet donors. This study was exempt from review by the Institutional Review Board at Washington University in St. Louis (WashU).

### Mice

*Acod1^-/-^* (B6/N), *Acod1^flox^* mice crossed to *Lyz2*-Cre mice (22), and *Irf1^-/-^*(75) mice have been described and were a gift of Michael Diamond (WashU). *Acod1^-/-^* mice were backcrossed to B6/J mice using speed congenics (Transnetyx). *Stat1^-/-^* mice (Jax, 012606) were a gift of Megan Baldridge (WashU) or purchased from Jax in some experiments and have been described (76). C57BL/6J mice were obtained from Jax (000664). Mice were bred at WashU and housed in a specific pathogen-free vivarium. Except where noted, mice were bred as heterozygous by heterozygous and littermates compared to each other. Animals were maintained on a 12 h light/dark cycle, had access to standard chow, and acclimated for 6–8 days after cage transfers prior to experimentation. For survival studies, 11–12-week-old mice were anesthetized with ketamine/xylazine and intranasally infected with viruses as indicated. Animals were monitored daily for clinical symptoms and every other day for body weight changes. Mice were euthanized if body weight fell below 70% of baseline or they were moribund and unable to reach food and water.

### Mammalian tissue culture

BV2 microglial cells were previously described (77). MDCK cells were a gift of Ashley Steed (WashU). 293T cells, and Plat-E cells (Cell Biolabs, Inc.), were a gift of Skip Virgin (WashU). Mouse Lung Epithelial cells 12 (MLE-12) were a gift of Hrish Kulkarni (WashU), originally obtained from ATCC (CRL-2110). exAMs were generated as described (78). BALB/3T12-3 cells (ATCC, CCL-164), have been described (79), and were cultured with 10% calf serum (ATCC, 30-2031). MA104 cells have been described (80). Vero cells expressing TMPRSS2 (Vero/T) were a gift of Siyuan Ding (WashU) and have been described (81). Vero E6 cells stably transfected with a plasmid encoding hTMPRSS2-T2A-hACE2 (Vero-A/T) were a gift of Barney Graham (NIH) (BEI, NR-54970). For Hoxb8 conditionally immortalized macrophages, bone marrow progenitors from mice of the indicated genotypes (*Irf1^+/+^* and *Irf1^-/-^*) were transduced with ER-Hoxb8 retrovirus produced in Plat-E cells as described (82). For CIM differentiation, progenitors were pelleted, washed in PBS, and resuspended in CIM differentiation medium consisting of DMEM (Gibco, 11960-051), 10% Fetal Bovine Serum (FBS) (Biowest, S1620), 10% CMG14–12 conditioned medium (for M2-like macrophages) or 10% GM-CSF/CHO conditioned medium (for M1-like macrophages), 1% GlutaMAX (Gibco, 35050-061), and 1% sodium pyruvate (Gibco, 11360-070). Cells were differentiated in non-treated tissue culture flasks for 5–7 days. CIMs were harvested by scraping in ice-cold PBS containing 2 mM EDTA. The cells were then washed with PBS and seeded in their respective differentiation medium, followed by a resting period of 2–3 days prior to stimulation. Primary mouse bone marrow-derived macrophages (BMDMs) were generated from wild-type mice and cultured for 7 days in DMEM (Gibco, 11960-051) supplemented with 10% heat-inactivated FBS, 10% CMG14–12 conditioned medium, 1% sodium pyruvate, and 1% GlutaMAX. Transformed cell lines were tested for mycoplasma contamination at the GESC at WashU and were negative. STR profiling was performed on MLE-12 cells, with no reference file publicly deposited, and available on request (83). Normal donor PBMCs were obtained from anonymous healthy platelet donors’ leukocyte reduction system chambers (Impact Life), as previously described (84). For generating human monocyte-derived macrophages, a cryovial containing PBMCs was rapidly thawed in a 37°C water bath. Immediately after thawing, the contents of each 1 mL cryovial were transferred into 10 mL of prewarmed RPMI-1640 medium supplemented with 20% FBS, 1% Pen/Strep, 1% Sodium pyruvate, 1% Glutamate, 1% Hepes, 1% non-essential amino acids, and 100 µM β-mercaptoethanol. The cells were cultured in RPMI-1640 supplemented with 10% FBS and 50 ng/mL macrophage colony-stimulating factor (M-CSF). Cells were seeded in 15-cm culture dishes and maintained at 37°C in a humidified incubator with 5% CO₂ to allow monocyte adherence and differentiation. After 3 days, 5 mL of fresh, complete medium was added. Cultures were maintained for 7 days to obtain monocyte-derived macrophages. Differentiated macrophages were washed three times with 10 mL of pre-warmed (37°C) phosphate-buffered saline (PBS) without Ca^2+^ and Mg^2+^. Subsequently, 10 mL of pre-warmed 0.25% trypsin–EDTA solution was added to each dish, and the cells were incubated at 37 °C for 10–15 min. Cell detachment was monitored by microscopic examination, and approximately 90% of the macrophages were expected to become rounded and detach. Trypsinization was stopped by adding 10 mL of RPMI-1640 medium supplemented with 10% FBS. The cell suspension was transferred to a 50 mL polypropylene tube and centrifuged at 300 x g for 5 min. After discarding the supernatant, the cell pellet was gently resuspended in 10 mL of complete culture medium, counted and reseeded into 6-well plates. The cells were allowed to rest for 48 h before stimulation.

### Viral infections and quantitation

All viral infections were performed under containment approved by the Institutional Biological & Chemical Safety Committee (IBC) at WashU. Influenza A virus A/Puerto Rico/8/1934 (PR8, H1N1) was obtained from Jacco Boon (WashU), propagated on MDCK cells, and has been described (85). MCMV expressing GFP (MCMV-GFP) was a gift of Taryn Bigley (WashU), propagated on BALB/3T12-3 cells, and has been described (86). VSV-EGFP was a gift of Sean Whelan (WashU), propagated on MA104 cells, and has been described (80). Mouse-adapted SARS-CoV-2 virus (MA10) was obtained from Michael Diamond (WashU), propagated on Vero cells expressing TMPRSS2, and has been described (87). MA10 was quantified from mouse lungs by plaque assay on Vero-A/T cells as described (80). Mice were infected with 8e4 PFU MA10 or the dose of PR8 indicated in 50 µL PBS under ketamine and xylazine anesthesia. BV2 cells were infected at 3 MOI of IAV, by the multiple of TCID_50_ of VSV-EGFP as indicated, or with 3 MOI of MCMV-GFP. Cells were pre-treated with IFNγ (3 U/mL) 6 hours before infection with VSV-EGFP or MCMV-GFP.

### Plasmids and vectors

All plasmids used in the study are listed in **Table S1**. Single-guide RNAs (sgRNAs) targeting exonic regions of each gene were designed and ligated into the BsmBI site in LentiGuide-Puro vector (Addgene, 52963) as described (88). CRISPR activation plasmids were generated by cloning duplexed primers (see **Table S1** for target sequences) into the BsmBI site in pXPR_502 (Addgene, 96923) (a gift from John Doench). Constructs were transformed into Stbl3 chemically competent E. coli cells (Zymo Research, T3001), and positive clones were selected on LB agar plates containing ampicillin. To generate the *Acod1* reporter vectors, endogenous promoter regions of *Acod1* were amplified from genomic DNA (gDNA) extracted from Hoxb8 cells from mice on the BL6/J background. Two promoter regions were targeted: a short region (139 bp) and a longer region (341 bp) (chr14:103,284,109-103,284,449 (mm39)) containing the TATAA box just proximal to the TSS, and the plasmid backbone was amplified with primers listed in **Table S2**. PCR amplification was performed using Q5 High-Fidelity DNA Polymerase (New England Biolabs (NEB), M0494) with the primers indicated. A custom mKate2 reporter vector with a unique ApaI site and MCS (VectorBuilder.com, VB201113-1230sya) flanking the MSCV promoter was generated. A version lacking the MSCV promoter (VectorBuilder.com, VB231106-1085vkr) was used as a template for test promoter insertions and amplified with pLV delMSCV short_fwd and pLV delMSCV short_rev or pLV delMSCV long_fwd and pLV delMSCV long_rev. The PCR products were purified using gel extraction (Zymo Research), and assembled using HiFi assembly (NEB, E2621L). Deletion and point mutants were generated on the p.*Acod1*(-341) backbone using Q5 site-directed mutagenesis (NEB, E0552S). mIrf1 (cDNA sequence from NM_001159396.1) and hIRF1 (cDNA sequence from NM_002198.3) were each amplified from gBlocks (IDT) and inserted with Gibson assembly into pCDH-IRES-Puro digested with NotI (a derivative of pCDH-EF1a-T2A-Puro generated by Gibson (System Biosciences, CD522A-1)). The scrambled sequence to maintain the murine ISRE GC content (0.33) was generated using https://faculty.ucr.edu/~mmaduro/random.htm. Primers used to generate fragments for assembly reactions and for SDM are indicated in **Table S2**. All constructs were confirmed via U6 promoter priming and Sanger sequencing for pXPRa vectors (Genewiz), or by whole-plasmid sequencing for reporter vectors (Plasmidsaurus). For lentiviral production, HEK293T cells were co-transfected with the plasmid and packaging plasmids psPax2 (Addgene, 12260) and VSV-G (Addgene, 12259) using TransIT-LT1 (Mirus, MIR 2300). Viral supernatants were collected 36–48 h post-transfection, filtered, and used to spinoculate BV2 cells stably expressing Cas9 (Addgene, 52962). Transduced cells were selected and maintained in culture medium supplemented with puromycin (4 μg/mL; Thermo Fisher Scientific) and blasticidin (4 μg/mL; Thermo Fisher Scientific).

### CRISPR Knockout and activation cell line generation

*Stat1*^KO^, *Irf1*^KO^, and *Tnf*^KO^ cells have been described (88, 89). *Acod1*^KO^ clonal cells were generated similarly, and p65/NF-κB pooled knockouts were generated as described (88). Lentivirus was generated, and stable cell lines were generated as described (88). To generate *Acod1* and *Irf1* CRISPRa BV2 cells, HEK293T cells were used to produce lentiviral particles carrying dCas9-VP64, MS2-p65-HSF1, and gene-specific sgRNAs. BV2 cells of the indicated genotype were transduced with lentiviral particles and selected using appropriate antibiotics to establish stable cell lines. Knockout efficiency was validated by immunoblotting and as described. Acod1 and Irf1 activation was confirmed by immunoblotting. Cas9 efficiency was measured as described (90). Cas9-VP64 efficiency was measured by surface staining of CD4 by flow cytometry.

### Cell Treatments

For qPCR and immunoblot, BV2 microglial cells were seeded in 6-well plates at a density of 3 × 10^5^ cells per well and cultured overnight before stimulation with LPS (Sigma, L2880) (100 ng/mL), IFNγ (BioLegend, 575308) (10 U/mL), TNF (PeproTech, 315-01A) (25 ng/mL), IFN-β (100 ng/mL) (BioLegend, 581302), IFN-λ2 (50 ng/mL) (PeproTech, 250-33), IL-1β (10 µg/mL) (PeproTech, 211-11B), Poly(I:C) HMW (20 µg/mL) (InvivoGen, tlrl-pic), and ODN1668 (1 µM) (InvivoGen, tlrl-1668) for 24 h unless indicated otherwise. BMDMs and CIMs were seeded at 1 × 10⁶ cells per well in untreated 6-well plates and treated with LPS (100 ng/mL), IFNγ (100 U/mL), and TNF (50 ng/mL). For TNF neutralization experiments, BV2 and CIMs were pretreated with TNF-neutralizing antibody (clone TN3–19.2; Leinco, T258) and isotype control antibody (PIP; Leinco, I-140) at doses indicated for 30 min prior to IFNγ stimulation, and/or at 12 h post-treatment as indicated. For Ifnar1 neutralization experiments, cells were pre-treated with anti-Ifnar1 (10µg/mL) 1 h prior to IFN treatment (clone MAR1-5A3; Leinco, I-401). For cell viability assays, BV2 cells were seeded in 96-well plates at density a of 5e3 cells/well with IFNγ dose and times indicated.

### qPCR

Total RNA was isolated from cells harvested in TRI reagent (Zymo, R2050-1-200) using the Zymo Direct-zol RNA MiniPrep Plus Kit (Zymo, 11-331PB) following the manufacturer’s protocol. RNA concentration and purity were assessed by using a NanoDrop spectrophotometer (Thermo Fisher Scientific). cDNA was synthesized from 1 µg of total RNA using the ImProm-II Reverse Transcriptase according to the manufacturer’s instructions (Promega, A3803). Quantitative real-time PCR (qPCR) was performed with TaqMan Gene Expression Assays on a QuantStudio 3 Real-Time PCR System (Applied Biosystems) in a 20 μL reaction containing cDNA, AmpliTaq Gold (Thermo Fisher Scientific, N8080249), and the corresponding probe/primer mix. Thermal cycling conditions were: 50 °C for 2 min, 95 °C for 10 min, followed by 40 cycles of 95 °C for 15 s and 60 °C for 1 min. Primer sets for *Acod1*, *Tnf*, *Cxcl10*, *Mx1* and *Rps29* are shown in **Table S2** using synthetic amplicons (IDT) or plasmids containing cDNA as standard curve diluted in tRNA (Thermo Fisher Scientific, AM7119) where indicated.

### Immunoblotting

After the completion of the desired treatment period, cell pellets were resuspended in 100 µL of ice-cold RIPA buffer (Thermo Fisher Scientific, 89901), supplemented with Halt protease and phosphatase inhibitor cocktail (Thermo Fisher Scientific, 815-968-0747), and incubated on ice for 30 min. Lysates were clarified by centrifugation at 12,000 × RCF at 4°C for 10 min, and the clarified supernatants were denatured in 1 × final Laemmli buffer (Bio-Rad, 1610737) with β-mercaptoethanol (Bio-Rad, 1610710) at 95 °C for 5 min. Equal volumes of lysates from cells/tissues were resolved by SDS-PAGE on 7.5% polyacrylamide gels (Bio-Rad, 5678125, 5678124) and transferred onto PVDF membranes (Bio-Rad, 1704274) using a semi-dry transfer system (Bio-Rad, Trans-Blot Turbo). PVDF membranes were blocked for 1 h at room temperature in 5% non-fat milk prepared in TBST (TBS with 0.1% Tween-20), followed by overnight incubation at 4 °C with primary antibodies diluted in TBST containing 2.5% milk: Acod1 (Abcam, ab222411; 1:1000, Cell Signaling Technology (CST), 19857S; 1:2000), Irf1 (CST, 8478S; 1:1000), Stat1 (CST, 14994S; 1:1000), and p65 NF-κB (CST, 8242; 1:1000). After washing, membranes were incubated with IRDye secondary antibodies (LI-COR, 926-32211 and 925-68071; 1:10,000) for 1 h at room temperature, and images were captured on a ChemiDoc gel imaging system (Bio-Rad).

### RNA-seq

For BV2 experiments, cells were treated in two experiments with two technical replicate wells per condition. Bulk RNA-sequencing was performed using the MERCURIUS BRB-seq kit (Alithea Genomics) (91). RNA was extracted from adherent cells collected in TRI reagent (Zymo Research, R2057) using Direct-zol column extraction (Zymo Research, 11-331PB). Approximately 200 ng of RNA from each sample was used for reverse transcription reactions. 20 ng of pooled cDNA was used for the final tagmentation step. Sequencing was performed on an Element AVITI instrument with the following configuration: Read 1 = 28 cycles, Index 1 = 10 cycles, Read 2 = 140 cycles, Index 2 = 10 cycles. Sequencing depth was approximately 10–12 million reads per sample. Reads were demultiplexed by sample barcode with Cutadapt (v2.10), and the pooled library was aligned to the mouse genome (Ensembl GRCm38) with STARsolo (STAR v2.7.6a; uniquely mapping reads only) to obtain UMI-deduplicated gene counts. One sample (WT + IFNγ) failed (<100 reads) and was excluded from analysis. For cross-species experiments, mouse bone marrow-derived macrophages (BL6/J; 2 male, 2 female) and human monocyte-derived macrophages from peripheral blood (4 donors; 2 male, 2 female), each from two independent experiments, were differentiated with species-matched M-CSF and treated with species-matched IFNγ (100 U/mL, 8 h) or left untreated (mock), with treated and mock wells from the same animal or donor. Cells were collected and stabilized in DNA/RNA Shield (Zymo Research, R1100) and sequencing was performed at Plasmidsaurus. Briefly, poly(dT) prime libraries were sequenced on an Illumina NovaSeq X Plus with 90 bp reads. Reads were processed through the vendor pipeline (FastQC 0.12.1; fastp 0.24.0; STAR 2.7.11b; samtools 1.21; UMI-based deduplication with UMIcollapse 1.1.0; featureCounts, subread 2.1.1, strand-specific with fractional multi-mapper assignment) against Ensembl GRCm39 (GCA_000001635.9) with annotation release 114 for mouse and GRCh38 (GCA_000001405.29) for human. Both datasets were analyzed with one limma-voom pipeline (script Fig5_Fig7_limma_pipeline.R; R 4.5.3, edgeR 4.8.2, limma 3.66.0). Genes with low counts were removed with filterByExpr using experimental group as the grouping factor, libraries were normalized by TMM, and counts were modeled with voom and a linear model with one coefficient per group, without batch or pairing terms. Contrasts were tested with empirical-Bayes moderated t-statistics (eBayes) and Benjamini–Hochberg correction. For Fig. 5, eight libraries from a BV2 line generated as a Stat1 knockout were excluded before analysis because subsequent immunoblots demonstrated wild-type levels and they phenocopied WT cells in IFNγ responses, leaving 23 libraries and 10,018 expressed genes. All other experiments were performed with KO-validated cells. Genes were selected for the heat map of BV2 cells as follows: log2 counts per million (log2 CPM) were averaged within each group, and genes were retained if the mean difference between IFNγ-treated and untreated cells exceeded 1 in absolute value in at least one genotype (WT, Irf1KO, or Acod1KO; 1,963 of 10,018 expressed genes). Each comparison was then stringently classified with limma (decideTests; Benjamini–Hochberg FDR ≤0.001 and absolute log2 fold change ≥ 2) as induced, unchanged or suppressed. Genes were selected if they met one of three patterns: (i) induced by IFNγ in WT but in neither knockout (n = 107); (ii) induced in WT and Acod1KO but not Irf1KO, and significantly lower in both knockouts than in WT after IFNγ (n = 17); (iii) not classified as IFNγ-responsive in any genotype, but significantly lower in both knockouts than in WT after IFNγ (n = 17). The resulting 141 genes are shown as row z-scores of log2 CPM (prior count 0.001), generated in Phantasus (v1.27.1) (92). The columns and rows were clustered by one minus Pearson correlation and average linkage. Gene set enrichment analysis was performed for BV2 cells by testing the 140 co-regulated protein-coding genes for overlap with the mouse Hallmark gene sets (MH collection) using the Compute Overlaps tool on the GSEA-MSigDB portal, which calculates hypergeometric P values against all known mouse gene symbols with Benjamini–Hochberg FDR correction; the ten most significant sets are shown as the fraction of each gene set represented (k/K). For Fig. 7, counts (including fractional counts from multi-mapping reads) were summed per gene symbol and rounded; 13,542 mouse and 12,338 human genes were expressed. IFNγ vs. mock was tested within each species (FDR ≤ 0.05 and |log2 fold change| ≥ 1), and species were compared on the 9,253 genes with matching official symbols expressed in both. Fig. 7E shows per-animal or per-donor log2 fold changes, computed as the difference in TMM-normalized log2 counts per million between each IFNγ sample and its paired mock sample. Preranked GSEA for human and mouse macrophages was performed separately for each species with fgsea (v1.36.2; multilevel procedure, eps = 0). All genes passing the expression filter (12,338 human; 13,542 mouse) were ranked by the limma moderated t-statistic for the IFNγ versus mock comparison. MSigDB Hallmark gene sets (v2026.1.Hs) were obtained with msigdbr (v26.1.1); for mouse, the human Hallmark sets were mapped to mouse orthologs by msigdbr. Gene sets with 15–500 genes present in the ranked list were tested (49 of 50 sets in each species). Normalized enrichment scores (NES) are reported, and p-values were adjusted across the tested sets by the Benjamini–Hochberg method. For analysis of published datasets, processed RNA-seq counts for Acod1 from GSE75210 (GSE75210_myd88_exp.csv file) were compared with respect to different stimuli in wild-type and Myd88-/- bone marrow-derived macrophages (25). Counts for 765 induced genes that correlated with transcriptional reporter activity described in Figure 4 of O’Connell et al. were log2 transformed and hierarchically clustered using one minus Pearson correlation with average method in Phantasus. A set of 38 genes with a similar expression pattern to Acod1 belonging to the same cluster were selected for heatmap visualization in Fig. S1A. Results are summarized in **Tables S4-S6**. Raw and processed data will be available from GEO and to reviewers with a reviewer key.

### Flow cytometry

Cells were collected by trypsinization and stained with Zombie NIR (Biolegend, 423106) for 10 min at room temperature, washed with PBS and fixed in 2% PFA/PBS (Electron Microscopy Sciences, 15710). 2% PFA was diluted in Mg/Ca-free PBS (Thermo Fisher Scientific, 503027632). For surface CD4 expression, cells were stained with anti-mouse CD4. All antibodies used are listed in **Table S3.**

Data were acquired on a Cytek Aurora equipped with 5L and automated sample loader, except for WT BV2 cells with CD4 XPRa generated separately, which were analyzed on a FACSCanto II instrument. 20,000 events per sample were acquired. Untransduced, or in some cases ΔMSCV-transduced cells, were used as unstained in reporter assays. Singlets were gated on Zombie NIR using heat-killed or IFNγ/TNF-treated cells as positive controls for dead cells. For viral infections, cells were gated on singlet live cells, with mock cells as the GFP-negative population.

### ELISA

TNF levels were quantified using the Mouse TNF-α DuoSet ELISA Development Kit (R&D Systems, Cat. No. DY410-05) according to the manufacturer’s instructions. Briefly, 100 μL of standards and samples diluted in reagent diluent were added to each well. The assay was performed using the manufacturer’s recommended incubation, washing, detection antibody, streptavidin-HRP, and TMB substrate steps. Absorbance was measured at 450 nm, with a reference wavelength of 540 or 570 nm for background correction.

### Immunofluorescence and Microscopy

Live cells were stained with Hoechst 33342 for 15 min at 37°C and fixed with prewarmed 4% PFA fixative (Electron Microscopy Sciences, 15710) for 15 min at 37°C. 4% PFA was diluted in Mg/Ca-free PBS. Cells were then washed twice with PBS and permeabilized with perm buffer (PBS/0.5% TX100) for 5 min at room temperature. Following permeabilization, cells were blocked for 30 min at room temperature using blocking or staining solution containing PBS/5% BSA/0.1% Triton-X100. Cells were incubated overnight at 4°C with the appropriate primary antibody (CST, 8242) diluted in staining solution. After two washes with PBS, cells were incubated with the corresponding goat anti-mouse IgG DyLight™ 488 secondary antibody (Biolegend, 405312) for 1 h at room temperature. Cells were washed twice with PBS, and fluorescence images were acquired using an Agilent Cytation 7 imager. For live-cell imaging, cells were seeded the day prior to infection, then imaged every 2 h on the Cytation 7. For image analysis of VSV-GFP, a threshold level of 18,000 was applied to each GFP image; brightfield was adjusted between level 21,000–65,504. VSV inhibition by IFNγ was calculated by subtracting the percentage of infected cells in the IFNγ-treated condition from that in the untreated condition, dividing by the percentage of infected cells in the untreated condition, and multiplying by 100.

### Promoter reporter assays

The *Acod1* promoter -341 bp region and multiple transcription factor binding sites (p.Acod1(-341), p.Acod1(-279), p.Acod1(-225), ΔSPIC, ΔAP1, ΔREL, and ΔIRF) were cloned upstream of a reporter cassette in the pLV-MSCV-mKate vector. BV2 cells were transduced or 293T cells were transfected with a reporter construct, with co-transfection of empty vector or Irf1-expressing constructs, and stimulated with the indicated inflammatory cytokines. Following treatment, cells were harvested and analyzed by flow cytometry. Reporter expression was quantified based on mKate fluorescence intensity, with appropriate control-transduced cells used to establish background fluorescence. Changes in mKate-positive cells (in BV2) and/or mean fluorescence intensity in positive cells (293T) were used as measures of promoter activity.

### Cell Viability determination

Cell viability was measured using CellTiter-Glo (Promega G9242) luminescent assay kit as per the manufacturer’s instructions. Results are expressed as arbitrary luminescence units (AU).

### Measurement of ITA by LC-MS

Itaconic acid was extracted from 0.05 mL of protein lysate with protein precipitation in the presence of itaconic acid-^13^C5 as an internal standard. To improve liquid chromatography separation, ITA was derivatized with O-benzylhydroxylamine. The itaconic acid was analyzed using an AB Sciex 4000 QTRAP mass spectrometer (Ontario, Canada) coupled with a Shimadzu LC-20AD HPLC system (Columbia, MD). Data were processed with Analyst 1.6.3. The itaconic acid concentrations were calculated from the peak area ratio of itaconic acid to itaconic acid-^13^C_5._

### Bioinformatics analysis of promoter sequences

#### Promoter schematics and transcription factor motif analysis

sgRNA protospacer sequences were mapped by exact string match to the mouse reference genome (GRCm39) within ±3 kb of the transcription start site (TSS) of the Ensembl canonical transcript of Acod1 (ENSMUST00000022722) and Irf1 (ENSMUST00000108920), using sequence retrieved through the Ensembl REST API. Positions are reported relative to the TSS (TSS = +1). Predicted transcription factor binding sites were identified by scanning both strands of the region ±600 bp from each TSS with all 1,019 position frequency matrices in the JASPAR 2026 CORE vertebrates non-redundant collection. Matrices were converted to log-odds scores using a pseudocount of 0.8 and a uniform nucleotide background, and p-values were computed from the exact score distribution of each matrix; sites with p < 1 × 10⁻⁴ were retained. Motif density is shown as the number of distinct JASPAR profiles with a predicted site covering each base pair. For multiple sequence alignment, a 100-101 bp region including the TATA box corresponding to the murine Acod1 promoter (ENSMUSG00000022126, GRCm39, chr14:103,284,328-103,284,428) was retrieved from one-to-one orthologs from Ensembl Compara: Human (ENSG00000102794, T2T-CHM13v2.0, chr13: 76,172,052-76,172,151), chimpanzee (ENSPTRG00000005939, NHGRI_mPanTro3-v2.1_pri, chr14: 82,626,284-82,626,383), gorilla (ENSGGOG00000014878, NHGRI_mGorGor1-v2.1_pri, chr14:91,642,511-91,642,610), and rat (ENSRNOG00000009919, GRCr8, chr15:86,286,457-86,286,557). For each species, a window spanning 1.6 kb upstream to 0.3 kb downstream of the annotated transcription start was fetched from Ensembl (chimpanzee used a wider 25 kb window; the annotated chimpanzee start site is ∼1.9 kb further 5’ of the annotated gene start than in mouse). The mouse query was placed in each window by Smith-Waterman local alignment (match +2, mismatch -1, gap open -5, extend -1) and the hit was extended to cover the full 101 bp of query. The five extracted windows were aligned with MAFFT (‘--localpair --maxiterate 1000’, L-INS-i).

#### Promoter comparison between human and other catarrhine primate species

a time-calibrated phylogeny for species of interest was generated from timetree.org and manually annotated. TimeTree makes consensus dated phylogenies from a database of molecularly derived divergence times. Because recent genomic data from ancient human lineages are sparse in TimeTree, we used the generally accepted sister taxon relationship between Neandertals and Denisovans (*93*), and applied divergence times within the genus Homo based on Peyrégne et al. (*94*). Genotypes for the Altai Neandertal, the Vindija 33.19 Neandertal, and the Denisova 3 individual were taken from the chromosome 13 all-sites VCFs (chr13_mq25_mapab100.vcf.gz) published by the Max Planck Institute for Evolutionary Anthropology (https://cdna.eva.mpg.de/neandertal/Vindija/VCF/) (*95*). These were called on GRCh37 with snpAD and filtered to mapping quality ≥25 and the 35-mer mappability mask. An independent 14,013 bp Denisovan consensus sequence of the ACOD1 locus analyzed in Chen et al. 2023 was used to cross-check Denisova 3 (personal communication Paul Hime with Konrad Büssow). The promoter block was retrieved at its GRCh37 position (chr13:77,522,522–77,522,621, which corresponds to GRCh38 chr13:76,948,387–76,948,486). The concatenated VCF reference alleles reproduced the human block exactly. All three genomes had calls at all 100 positions (median depth 27–50×) and were homozygous for the reference allele throughout. A control window 304 bp downstream recovered the expected homozygous non-reference call (rs588702 T>C) in all three, so the absence of variants in the block reflects true reference identity rather than missing data. For both Neandertals, read pileups built directly from the published BAM files agreed with the VCF genotypes at every position. For Denisova 3, the consensus sequence was placed on GRCh37 using probes outside the promoter; it was identical to the human block and also reproduced the control variant. The derived G of the ISRE “GAAG” (GRCh38 chr13:76,948,450, ancestral A in chimpanzee, gorilla, mouse, and rat) was therefore present in all three archaic genomes as well as in modern humans. Coding assistance from Claude (Opus 5) was performed using the following tools and references: Ensembl REST (lookup / homology / sequence), MAFFT v7 L-INS-i, JASPAR CORE vertebrates (MA0050.2 IRF1, MA0107.1 RELA, MA0101.1 REL, MA0105.4 NFKB1, MA0488.1 JUN, MA0476.1 FOS and 10 further AP-1/ATF/IRF matrices), UniBind 2021 Robust collection, ENCODE TFBS clusters (hg38), Biopython 1.87. All sequences and genomic positions were confirmed by human experimenters.

## Software and statistical analysis

Raw numerical data were analyzed in Excel (Microsoft, v16.16.27). Statistical analyses were performed in Prism (GraphPad, v9.5.1). Flow cytometry data were analyzed in FlowJo (FlowJo, v10.10.0). Live-cell imaging was analyzed in Gen5 (Agilent). Immunoblot images were obtained on ChemiDoc (Bio-Rad), and quantitation was performed in Fiji. Claude Code Sonnet, Opus, or Mythos models (Anthropic) were used for some code generation for RNA-seq analysis and reviewed by human experimenters. Final figure layouts were arranged with Adobe Illustrator (Adobe, v31.0). No generative AI was used in figure generation or in text generation. All code used in this study will be publicly deposited on GitHub.

## Supplementary Materials

**Materials and Methods**

**Fig. S1 to S3**

**Tables S1 to S6**

**Movie S1 to S4**

## Acknowledgments

We thank Christina Stallings and lab members, and Cliff Luke for helpful discussions. We thank Michael Diamond (WashU) for *Irf1*^-/-^, *Acod1^-/-^*, and *Acod1^ΔLysM^* mice, Jacco Boon (WashU) for IAV/PR8, and Zhuoming Liu, Louis-Marie Bloyet, and Sean Whelan (WashU) for VSV-GFP. We thank Xiaoxia Cui, Jane Kouranova, and Monica Sentmanat in the Genome Engineering and Stem Cell Center (GESC@MGI) at WashU for CRISPR allele editing quantitation and cell line generation; Pamela Kell and Xuntian Jiang in the WashU Metabolomics Facility assistance with itaconate quantitation; and Todd Fehniger and Michelle Becker-Hapak (WashU) for provision of leukopaks and instruction on isolation.

## Author contributions

**Conceptualization:** GKC, EP, AC, and AO conceptualized the study.

**Investigation:** GKC, EP, AC, CG, LK, MB, APS, BD, ZX, SKP, LF, CG, SA, AZ, EX, SN, MRM, BDM, DB, TB, PMH, and AO, contributed to the investigation.

**Funding acquisition:** AO obtained funding for the study.

**Supervision:** AO supervised the study.

**Writing – original draft:** GKC, EP, and AO wrote the original draft.

**Writing – review & editing:** All authors reviewed and edited the final manuscript.

## Data and materials availability

All data and reagents available on request. Send all inquiries to.

## REFERENCES

1. D. Ye, P. Wang, L.-L. Chen, K.-L. Guan, Y. Xiong, Itaconate in host inflammation and defense. Trends Endocrinol. Metab. 35, 586–606 (2024).

2. R. Wu, F. Chen, N. Wang, D. Tang, R. Kang, ACOD1 in immunometabolism and disease. Cell. Mol. Immunol. 17, 822–833 (2020).

3. C. G. Peace, L. A. O’Neill, The role of itaconate in host defense and inflammation. J. Clin. Invest. 132, e148548 (2022).

4. J. Gu, W. Zhang, J. Zhang, S. Zeng, R. Xia, L. Cai, X. Zhong, S. Guo, H. Wang, Z.-S. Chen, Itaconate and its derivatives in human health and diseases. Signal Transduct. Target. Ther. 11, 363 (2026).

5. D. Degrandi, R. Hoffmann, C. Beuter-Gunia, K. Pfeffer, The proinflammatory cytokine-induced IRG1 protein associates with mitochondria. J. Interferon Cytokine Res. 29, 55–68 (2009).

6. C. G. Lee, N. A. Jenkins, D. J. Gilbert, N. G. Copeland, W. E. O’Brien, Cloning and analysis of gene regulation of a novel LPS-inducible cDNA. Immunogenetics 41, 263–270 (1995).

7. A. Tallam, T. M. Perumal, P. M. Antony, C. Jäger, J. V. Fritz, L. Vallar, R. Balling, A. Del Sol, A. Michelucci, Gene regulatory network inference of immunoresponsive gene 1 (IRG1) identifies interferon regulatory factor 1 (IRF1) as its transcriptional regulator in mammalian macrophages. PLoS One 11, e0149050 (2016).

8. B. P. Daniels, S. B. Kofman, J. R. Smith, G. T. Norris, A. G. Snyder, J. P. Kolb, X. Gao, J. W. Locasale, J. Martinez, M. Gale, The nucleotide sensor ZBP1 and kinase RIPK3 induce the enzyme IRG1 to promote an antiviral metabolic state in neurons. Immunity 50, 64–76. e4 (2019).

9. E.-M. Schuster, M. W. Epple, K. M. Glaser, M. Mihlan, K. Lucht, J. A. Zimmermann, A. Bremser, A. Polyzou, N. Obier, N. Cabezas-Wallscheid, TFEB induces mitochondrial itaconate synthesis to suppress bacterial growth in macrophages. Nat. Metab. 4, 856–866 (2022).

10. E. Zoler, I. Miodownik, S. Ben-Dor, D. Harari, J. Zahradnik, A. Afek, G. Schreiber, IRF1 is a context-dependent homeostatic gatekeeper of basal immunity and antiviral readiness. J. Biol. Chem. 302 (2026).

11. L. B. Ivashkiv, IFNγ: signalling, epigenetics and roles in immunity, metabolism, disease and cancer immunotherapy. Nat. Rev. Immunol. 18, 545–558 (2018).

12. R. J. Thapa, S. H. Basagoudanavar, S. Nogusa, K. Irrinki, K. Mallilankaraman, M. J. Slifker, A. A. Beg, M. Madesh, S. Balachandran, NF-κB protects cells from gamma interferon-induced RIP1-dependent necroptosis. Mol. Cell. Biol. 31, 2934–2946 (2011).

13. F. Chen, R. Wu, J. Liu, R. Kang, J. Li, D. Tang, The STING1-MYD88 complex drives ACOD1/IRG1 expression and function in lethal innate immunity. Iscience 25 (2022).

14. S. Shi, A. Blumenthal, C. M. Hickey, S. Gandotra, D. Levy, S. Ehrt, Expression of many immunologically important genes in Mycobacterium tuberculosis-infected macrophages is independent of both TLR2 and TLR4 but dependent on IFN-αβ receptor and STAT1. J. Immunol. 175, 3318–3328 (2005).

15. C. C. Bomfim, L. Fisher, E. P. Amaral, L. Mittereder, K. McCann, A. A. Correa, S. Namasivayam, M. Swamydas, M. Moayeri, J. M. Weiss, Mycobacterium tuberculosis induces Irg1 in murine macrophages by a pathway involving both TLR-2 and STING/IFNAR signaling and requiring bacterial phagocytosis. Front. Cell. Infect. Microbiol. 12, 862582 (2022).

16. S. Yin, Y. Tao, T. Li, C. Li, Y. Cui, Y. Zhang, S. Yin, L. Zhao, P. Hu, L. Cui, Itaconate facilitates viral infection via alkylating GDI2 and retaining Rab GTPase on the membrane. Signal Transduct. Target. Ther. 9, 371 (2024).

17. A. Sohail, A. A. Iqbal, N. Sahini, F. Chen, M. Tantawy, S. F. Waqas, M. Winterhoff, T. Ebensen, K. Schultz, R. Geffers, Itaconate and derivatives reduce interferon responses and inflammation in influenza A virus infection. PLoS Pathog. 18, e1010219 (2022).

18. J. W. Guarnieri, J. M. Dybas, H. Fazelinia, M. S. Kim, J. Frere, Y. Zhang, Y. Soto Albrecht, D. G. Murdock, A. Angelin, L. N. Singh, Core mitochondrial genes are down-regulated during SARS-CoV-2 infection of rodent and human hosts. Sci. Transl. Med. 15, eabq1533 (2023).

19. L. Chai, C. Li, X. Wang, Y. Qin, H. Sun, J. Du, L. Yang, D. Hu, J. Xiong, Z. Zhao, IRG1 catalyzed energy metabolite itaconic acid restrains type I interferon-dependent immune responses by alkylation of TBK1. Cell Rep. 44 (2025).

20. K. Ren, Y. Lv, Y. Zhuo, C. Chen, H. Shi, L. Guo, G. Yang, Y. Hou, R. X. Tan, E. Li, Suppression of IRG-1 reduces inflammatory cell infiltration and lung injury in respiratory syncytial virus infection by reducing production of reactive oxygen species. J. Virol. 90, 7313–7322 (2016).

21. A. S. Spahn, K. Rian, A. Gidon, C. Louet, V. Boyartchuk, T. H. Flo, M. W. Anthonsen, Human pneumovirus induces IFN-dependent expression of the immune-responsive gene 1 and is inhibited by 4-octyl itaconate in human macrophages. NAR Mol. Med. 3, ugag017 (2026).

22. S. Nair, J. P. Huynh, V. Lampropoulou, E. Loginicheva, E. Esaulova, A. P. Gounder, A. C. Boon, E. A. Schwarzkopf, T. R. Bradstreet, B. T. Edelson, Irg1 expression in myeloid cells prevents immunopathology during M. tuberculosis infection. J. Exp. Med. 215, 1035–1045 (2018).

23. D. Olagnier, E. Farahani, J. Thyrsted, J. Blay-Cadanet, A. Herengt, M. Idorn, A. Hait, B. Hernaez, A. Knudsen, M. B. Iversen, SARS-CoV2-mediated suppression of NRF2-signaling reveals potent antiviral and anti-inflammatory activity of 4-octyl-itaconate and dimethyl fumarate. Nat. Commun. 11, 4938 (2020).

24. P. Ribó-Molina, H. J. Weiss, B. Susma, S. van Nieuwkoop, L. Persoons, Y. Zheng, M. Ruzek, D. Daelemans, R. A. Fouchier, L. A. O’Neill, 4-Octyl itaconate reduces influenza A replication by targeting the nuclear export protein CRM1. J. Virol. 97, e01325–23 (2023).

25. D. J. O’Connell, R. Kolde, M. Sooknah, D. B. Graham, T. B. Sundberg, I. Latorre, T. S. Mikkelsen, R. J. Xavier, Simultaneous Pathway Activity Inference and Gene Expression Analysis Using RNA Sequencing. Cell Syst. 2, 323–334 (2016).

26. A.-J. Tong, X. Liu, B. J. Thomas, M. M. Lissner, M. R. Baker, M. D. Senagolage, A. L. Allred, G. D. Barish, S. T. Smale, A stringent systems approach uncovers gene-specific mechanisms regulating inflammation. Cell 165, 165–179 (2016).

27. G. E. Gifford, M.-L. Lohmann-Matthes, Gamma interferon priming of mouse and human macrophages for induction of tumor necrosis factor production by bacterial lipopolysaccharide. JNCI J. Natl. Cancer Inst. 78, 121–124 (1987).

28. M. Mir, L. Tolosa, V. J. Asensio, J. Lladó, G. Olmos, Complementary roles of tumor necrosis factor alpha and interferon gamma in inducible microglial nitric oxide generation. J. Neuroimmunol. 204, 101–109 (2008).

29. J. Y. Lee, K. E. Sullivan, Gamma interferon and lipopolysaccharide interact at the level of transcription to induce tumor necrosis factor alpha expression. Infect. Immun. 69, 2847–2852 (2001).

30. M. S. Hayden, S. Ghosh, in Seminars in immunology, (Elsevier, 2014), vol. 26, pp. 253–266.

31. S. R. Paludan, L. Malmgaard, S. Ellermann-Eriksen, L. Boscá, S. C. Mogensen, Interferon (IFN)-and herpes simplex virus/tumor necrosis factor-synergistically induce nitric oxide synthase 2 in macrophages through cooperative action of nuclear factor-B and IFN regulatory factor-1. Eur Cytokine Netw. 12, 297 (2001).

32. A.-C. Feng, B. J. Thomas, P. K. Purbey, F. M. de Melo, X. Liu, A. E. Daly, F. Sun, J. H.-H. Lo, L. Cheng, M. F. Carey, The transcription factor NF-κB orchestrates nucleosome remodeling during the primary response to Toll-like receptor 4 signaling. Immunity 57, 462–477. e9 (2024).

33. J. Jiang, L. Zhang, Q. Yang, S. Chen, M.-A. Sun, Comparative Transcriptomic Profiling in Two Widely Used Human Cell Lines Delineates Their Shared and Distinct Patterns of Interferon Responses. Biology 15, 1418 (2026).

34. L. J. Pagliari, H. Perlman, H. Liu, R. M. Pope, Macrophages require constitutive NF-κB activation to maintain A1 expression and mitochondrial homeostasis. Mol. Cell. Biol. 20, 8855–8865 (2000).

35. F. de D’Acquisto, F. De Cristofaro, M. C. Maiuri, G. Tajana, R. Carnuccio, Protective role of nuclear factor kappa B against nitric oxide-induced apoptosis in J774 macrophages. Cell Death Differ. 8, 144–151 (2001).

36. Y. Ma, V. Temkin, H. Liu, R. M. Pope, NF-κB protects macrophages from lipopolysaccharide-induced cell death: the role of caspase 8 and receptor-interacting protein. J. Biol. Chem. 280, 41827–41834 (2005).

37. H.-M. Shin, M.-H. Kim, B. H. Kim, S.-H. Jung, Y. S. Kim, H. J. Park, J. T. Hong, K. R. Min, Y. Kim, Inhibitory action of novel aromatic diamine compound on lipopolysaccharide-induced nuclear translocation of NF-κB without affecting IκB degradation. FEBS Lett. 571, 50–54 (2004).

38. W. P. Mboko, M. M. Rekow, M. P. Ledwith, P. T. Lange, K. E. Schmitz, S. Anderson, V. L. Tarakanova, Interferon regulatory factor 1 and type I interferon cooperate to control acute gammaherpesvirus infection. J. Virol. 91, 10.1128/jvi.01444-16 (2017).

39. S. M. O’Carroll, C. G. Peace, J. E. Toller-Kawahisa, Y. Min, A. Hooftman, S. Charki, L. Kehoe, M. J. O’Sullivan, A. Zoller, A. F. Mcgettrick, Itaconate drives mtRNA-mediated type I interferon production through inhibition of succinate dehydrogenase. Nat. Metab. 6, 2060–2069 (2024).

40. T. Paulenda, B. Echalar, L. Potuckova, V. Vachova, D. A. Kleverov, J. Mehringer, E. Potekhina, A. Jacoby, D. Sen, C. Nelson, Itaconate modulates immune responses via inhibition of peroxiredoxin 5. Nat. Metab. 7, 1183–1203 (2025).

41. I. Meyts, J.-L. Casanova, Viral infections in humans and mice with genetic deficiencies of the type I IFN response pathway. Eur. J. Immunol. 51, 1039–1061 (2021).

42. A. O. Hassan, J. B. Case, E. S. Winkler, L. B. Thackray, N. M. Kafai, A. L. Bailey, B. T. McCune, J. M. Fox, R. E. Chen, W. B. Alsoussi, A SARS-CoV-2 infection model in mice demonstrates protection by neutralizing antibodies. Cell 182, 744–753. e4 (2020).

43. M. Gao, Y. Qi, J. Zhang, IRF1 amplifies HSV-1-triggered antiviral innate immunity in a feed-forward manner. Cell Insight 4, 100255 (2025).

44. J. Wang, H. Li, B. Xue, R. Deng, X. Huang, Y. Xu, S. Chen, R. Tian, X. Wang, Z. Xun, M. Sang, H. Zhu, IRF1 Promotes the Innate Immune Response to Viral Infection by Enhancing the Activation of IRF3. J. Virol. 94, e01231–20 (2020).

45. T. Kuriakose, M. Zheng, G. Neale, T.-D. Kanneganti, IRF1 is a transcriptional regulator of ZBP1 promoting NLRP3 inflammasome activation and cell death during influenza virus infection. J. Immunol. 200, 1489–1495 (2018).

46 B. Beutler, P. Krebs, E. M. Y. Moresco, N. Xiao, Record for “endeka,” https://mutagenetix.utsouthwestern.edu, (accessed 8 December 2026).

47. T. Ohteki, H. Yoshida, T. Matsuyama, G. S. Duncan, T. W. Mak, P. S. Ohashi, The Transcription Factor Interferon Regulatory Factor 1 (IRF-1) Is Important during the Maturation of Natural Killer 1.1+ T Cell Receptor–α/β+(NK1+ T) Cells, Natural Killer Cells, and Intestinal Intraepithelial T Cells. J. Exp. Med. 187, 967–972 (1998).

48. K. Ogasawara, S. Hida, N. Azimi, Y. Tagaya, T. Sato, T. Yokochi-Fukuda, T. A. Waldmann, T. Taniguchi, S. Taki, Requirement for IRF-1 in the microenvironment supporting development of natural killer cells. Nature 391, 700–703 (1998).

49. J. W. Schoggins, S. J. Wilson, M. Panis, M. Y. Murphy, C. T. Jones, P. Bieniasz, C. M. Rice, A diverse range of gene products are effectors of the type I interferon antiviral response. Nature 472, 481–485 (2011).

50. N. S. Maloney, L. B. Thackray, G. Goel, S. Hwang, E. Duan, P. Vachharajani, R. Xavier, H. W. Virgin, Essential cell-autonomous role for interferon (IFN) regulatory factor 1 in IFN-γ-mediated inhibition of norovirus replication in macrophages. J. Virol. 86, 12655–12664 (2012).

51. D. A. Chesler, C. Dodard, G. Y. Lee, D. E. Levy, C. S. Reiss, Interferon-γ–induced inhibition of neuronal vesicular stomatitis virus infection is STAT1 dependent. J. Neurovirol. 10, 57–63 (2004).

52. J. Rosain, A.-L. Neehus, J. Manry, R. Yang, J. Le Pen, W. Daher, Z. Liu, Y.-H. Chan, N. Tahuil, Ö. Türel, Human IRF1 governs macrophagic IFN-γ immunity to mycobacteria. Cell 186, 621–645. e33 (2023).

53. K. A. Kropp, K. A. Robertson, G. Sing, S. Rodriguez-Martin, M. Blanc, P. Lacaze, M. F. N. Hassim, M. R. Khondoker, A. Busche, P. Dickinson, Reversible inhibition of murine cytomegalovirus replication by gamma interferon (IFN-γ) in primary macrophages involves a primed type I IFN-signaling subnetwork for full establishment of an immediate-early antiviral state. J. Virol. 85, 10286–10299 (2011).

54. R. M. Presti, J. L. Pollock, A. J. Dal Canto, A. K. O’Guin, H. W. Virgin IV, Interferon γ regulates acute and latent murine cytomegalovirus infection and chronic disease of the great vessels. J. Exp. Med. 188, 577–588 (1998).

55. J. A. Fernandez, E. G. Rodrigues, M. Tsuji, Multifactorial protective mechanisms to limit viral replication in the lung of mice during primary murine cytomegalovirus infection. Viral Immunol. 13, 287–295 (2000).

56. B. Runge, H. Oktay, I. J. Fucci, E. M. Merten, S. G. Tarasov, L. Fan, D. C. F. Monteiro, Robust structural, kinetic and biophysical characterization of wild-type human ACOD1, selected mutants and their interaction with citraconate. J. Struct. Biol. X 14, 100157 (2026).

57. F. Chen, P. Lukat, A. A. Iqbal, K. Saile, V. Kaever, J. Van Den Heuvel, W. Blankenfeldt, K. Büssow, F. Pessler, Crystal structure of *cis*-aconitate decarboxylase reveals the impact of naturally occurring human mutations on itaconate synthesis. Proc. Natl. Acad. Sci. 116, 20644–20654 (2019).

58. F. Chen, I. Yalcin, M. Zhao, C. Chen, W. Blankenfeldt, F. Pessler, K. Büssow, Amino acid positions near the active site determine the reduced activity of human ACOD1 compared to murine ACOD1. Sci. Rep. 13, 10360 (2023).

59. A. Michelucci, T. Cordes, J. Ghelfi, A. Pailot, N. Reiling, O. Goldmann, T. Binz, A. Wegner, A. Tallam, A. Rausell, Immune-responsive gene 1 protein links metabolism to immunity by catalyzing itaconic acid production. Proc. Natl. Acad. Sci. 110, 7820–7825 (2013).

60. A. S. Krebs, T. Lazarov, A. T. Reynolds, K. A. Dill-McFarland, A. Xie, J. M. Bean, M. Du, O. Levy, J. A. Buglino, A. Zhong, Human iPSC-derived alveolar macrophages reveal macrophage subtype functions of itaconate in M. tuberculosis defense. JCI Insight 11, e198342 (2026).

61. A. Gidon, C. Louet, L. M. Røst, P. Bruheim, T. H. Flo, The tumor necrosis factor alpha and interleukin 6 auto-paracrine signaling loop controls Mycobacterium avium infection via induction of IRF1/IRG1 in human primary macrophages. MBio 12, 10.1128/mbio.02121-21 (2021).

62. H. Feng, Y.-B. Zhang, J.-F. Gui, S. M. Lemon, D. Yamane, Interferon regulatory factor 1 (IRF1) and anti-pathogen innate immune responses. PLoS Pathog. 17, e1009220 (2021).

63. S. Aly, J. Mages, N. Reiling, U. Kalinke, T. Decker, R. Lang, S. Ehlers, Mycobacteria-induced granuloma necrosis depends on IRF-1. J. Cell. Mol. Med. 13, 2069–2082 (2009).

64. V. Vila-del Sol, C. Punzón, M. Fresno, IFN-gamma-induced TNF-alpha expression is regulated by interferon regulatory factors 1 and 8 in mouse macrophages. J. Immunol. 181, 4461–4470 (2008).

65. E. L. Mills, D. G. Ryan, H. A. Prag, D. Dikovskaya, D. Menon, Z. Zaslona, M. P. Jedrychowski, A. S. Costa, M. Higgins, E. Hams, Itaconate is an anti-inflammatory metabolite that activates Nrf2 via alkylation of KEAP1. Nature 556, 113–117 (2018).

66. R. S. Malireddi, R. R. Bynigeri, R. Mall, J. P. Connelly, S. M. Pruett-Miller, T.-D. Kanneganti, Inflammatory cell death, PANoptosis, screen identifies host factors in coronavirus innate immune response as therapeutic targets. *Commun*. Biol. 6, 1071 (2023).

67. F. Chen, W. A. M. Elgaher, M. Winterhoff, K. Büssow, F. H. Waqas, E. Graner, Y. Pires-Afonso, L. Casares Perez, L. De la Vega, N. Sahini, Citraconate inhibits ACOD1 (IRG1) catalysis, reduces interferon responses and oxidative stress, and modulates inflammation and cell metabolism. Nat. Metab. 4, 534–546 (2022).

68. A. Swain, M. Bambouskova, H. Kim, P. S. Andhey, D. Duncan, K. Auclair, V. Chubukov, D. M. Simons, T. P. Roddy, K. M. Stewart, Comparative evaluation of itaconate and its derivatives reveals divergent inflammasome and type I interferon regulation in macrophages. Nat. Metab. 2, 594–602 (2020).

69. J. V. Price, D. Russo, D. X. Ji, R. A. Chavez, L. DiPeso, A. Y.-F. Lee, J. Coers, R. E. Vance, IRG1 and inducible nitric oxide synthase act redundantly with other interferon-gamma-induced factors to restrict intracellular replication of Legionella pneumophila. Mbio 10, 10.1128/mbio.02629-19 (2019).

70. M. Diotallevi, C. Outeiral, P. Patel, G. S. Purvis, S. Chuaiphichai, T. Nicol, F. Ayaz, D. A. Nissley, G. O. Krasnoselska, S. Hester, iNOS modulates inflammatory responses in an NO-independent manner through direct interaction with IRG1 in mitochondria. Nat. Metab. 1–14 (2026).

71. G.-R. Jones, B. Drury, T. Alegbe, B. T. Harris, M. Krzak, E. Thompson, L. M. Hegarty, S. Benson, S. Rogatti, C. S. Iliakis, ACOD1 counteracts inflammatory programming in intestinal monocyte-derived cells during inflammatory bowel disease. Sci. Immunol. 11, eaec6061 (2026).

72. T. Ramalho, P. A. Assis, O. Ojelabi, L. Tan, B. Carvalho, L. Gardinassi, O. Campos, P. L. Lorenzi, K. A. Fitzgerald, C. Haynes, Itaconate impairs immune control of Plasmodium by enhancing mtDNA-mediated PD-L1 expression in monocyte-derived dendritic cells. Cell Metab. 36, 484–497. e6 (2024).

73. F. Stei, E. F. McCaffrey, B. Zessin, J. Pioch, S. Simm, B. Stubbe, R. Ewert, F. Verreck, B. E. Schneider, A. Dorhoi, Species-specific iNOS expression distinguishes epithelial and myeloid IFNγ responses in tuberculosis. bioRxiv (2026).

74. J. D. Bailey, M. Diotallevi, T. Nicol, E. McNeill, A. Shaw, S. Chuaiphichai, A. Hale, A. Starr, M. Nandi, E. Stylianou, Nitric oxide modulates metabolic remodeling in inflammatory macrophages through TCA cycle regulation and itaconate accumulation. Cell Rep. 28, 218–230. e7 (2019).

75. J. D. Brien, S. Daffis, H. M. Lazear, H. Cho, M. S. Suthar, M. Gale Jr, M. S. Diamond, Interferon regulatory factor-1 (IRF-1) shapes both innate and CD8+ T cell immune responses against West Nile virus infection. PLoS Pathog. 7, e1002230 (2011).

76. S. Aggarwal, F. C. Walker, J. S. Weagley, B. T. McCune, X. Wu, L. A. Schriefer, H. Makimaa, D. Lawrence, P. Sridhar, M. T. Baldridge, Interferons and tuft cell numbers are bottlenecks for persistent murine norovirus infection. PLoS Pathog. 20, e1011961 (2024).

77. B. Stansley, J. Post, K. Hensley, A comparative review of cell culture systems for the study of microglial biology in Alzheimer’s disease. J. Neuroinflammation 9, 115 (2012).

78. A.-D. Gorki, D. Symmank, S. Zahalka, K. Lakovits, A. Hladik, B. Langer, B. Maurer, V. Sexl, R. Kain, S. Knapp, Murine ex vivo cultured alveolar macrophages provide a novel tool to study tissue-resident macrophage behavior and function. Am. J. Respir. Cell Mol. Biol. 66, 64–75 (2022).

79. S. J. Piersma, J. Poursine-Laurent, L. Yang, G. N. Barber, B. A. Parikh, W. M. Yokoyama, Virus infection is controlled by hematopoietic and stromal cell sensing of murine cytomegalovirus through STING. Elife 9, e56882 (2020).

80. J. B. Case, P. W. Rothlauf, R. E. Chen, Z. Liu, H. Zhao, A. S. Kim, L.-M. Bloyet, Q. Zeng, S. Tahan, L. Droit, Neutralizing antibody and soluble ACE2 inhibition of a replication-competent VSV-SARS-CoV-2 and a clinical isolate of SARS-CoV-2. Cell Host Microbe 28, 475–485. e5 (2020).

81. R. Zang, M. F. G. Castro, B. T. McCune, Q. Zeng, P. W. Rothlauf, N. M. Sonnek, Z. Liu, K. F. Brulois, X. Wang, H. B. Greenberg, TMPRSS2 and TMPRSS4 promote SARS-CoV-2 infection of human small intestinal enterocytes. Sci. Immunol. 5, eabc3582 (2020).

82. G. G. Wang, K. R. Calvo, M. P. Pasillas, D. B. Sykes, H. Häcker, M. P. Kamps, Quantitative production of macrophages or neutrophils ex vivo using conditional Hoxb8. Nat. Methods 3, 287–293 (2006).

83. C. Guo, A. Sansone, M. Barry, S. S. Bais, A. L. Bailey, A. Orvedahl, A dual-function adenoviral system for transgene delivery and host factor gene editing in a murine SARS-CoV-2 infection model. Mol. Ther. Adv. 34, 201885 (2026).

84. R. Romee, S. E. Schneider, J. W. Leong, J. M. Chase, C. R. Keppel, R. P. Sullivan, M. A. Cooper, T. A. Fehniger, Cytokine activation induces human memory-like NK cells. Blood J. Am. Soc. Hematol. 120, 4751–4760 (2012).

85. G. D. Williams, A. K. Pinto, B. Doll, A. C. Boon, A North American H7N3 influenza virus supports reassortment with 2009 pandemic H1N1 and induces disease in mice without prior adaptation. J. Virol. 90, 4796–4806 (2016).

86. S. C. Henry, K. Schmader, T. T. Brown, S. E. Miller, D. N. Howell, G. G. Daley, J. D. Hamilton, Enhanced green fluorescent protein as a marker for localizing murine cytomegalovirus in acute and latent infection. J. Virol. Methods 89, 61–73 (2000).

87. S. R. Leist, K. H. Dinnon, A. Schäfer, L. V. Tse, K. Okuda, Y. J. Hou, A. West, C. E. Edwards, W. Sanders, E. J. Fritch, A mouse-adapted SARS-CoV-2 induces acute lung injury and mortality in standard laboratory mice. Cell 183, 1070–1085. e12 (2020).

88. A. Orvedahl, M. R. McAllaster, A. Sansone, B. F. Dunlap, C. Desai, Y.-T. Wang, D. R. Balce, C. J. Luke, S. Lee, R. C. Orchard, M. N. Artyomov, S. A. Handley, J. G. Doench, G. A. Silverman, H. W. Virgin, Autophagy genes in myeloid cells counteract IFNγ-induced TNF-mediated cell death and fatal TNF-induced shock. Proc. Natl. Acad. Sci. U. S. A. 116, 16497–16506 (2019).

89. M. R. McAllaster, J. Bhushan, D. R. Balce, A. Orvedahl, A. Park, S. Hwang, M. E. Sullender, L. D. Sibley, H. W. Virgin, Autophagy gene-dependent intracellular immunity triggered by interferon-γ. mBio 14, e0233223 (2023).

90. M. F. Sentmanat, S. T. Peters, C. P. Florian, J. P. Connelly, S. M. Pruett-Miller, A survey of validation strategies for CRISPR-Cas9 editing. Sci. Rep. 8, 888 (2018).

91. D. Alpern, V. Gardeux, J. Russeil, B. Mangeat, A. C. Meireles-Filho, R. Breysse, D. Hacker, B. Deplancke, BRB-seq: ultra-affordable high-throughput transcriptomics enabled by bulk RNA barcoding and sequencing. Genome Biol. 20, 71 (2019).

92. M. Kleverov, D. Zenkova, V. Kamenev, M. Sablina, M. N. Artyomov, A. A. Sergushichev, Phantasus, a web application for visual and interactive gene expression analysis. Elife 13, e85722 (2024).

93. D. Reich, R. E. Green, M. Kircher, J. Krause, N. Patterson, E. Y. Durand, B. Viola, A. W. Briggs, U. Stenzel, P. L. F. Johnson, T. Maricic, J. M. Good, T. Marques-Bonet, C. Alkan, Q. Fu, S. Mallick, H. Li, M. Meyer, E. E. Eichler, M. Stoneking, M. Richards, S. Talamo, M. V. Shunkov, A. P. Derevianko, J.-J. Hublin, J. Kelso, M. Slatkin, S. Pääbo, Genetic history of an archaic hominin group from Denisova Cave in Siberia. Nature 468, 1053–1060 (2010).

94. S. Peyrégne, D. Massilani, Y. Swiel, M. J. Boyle, L. N. M. Iasi, A. P. Sümer, A. B. Mesa, C. De Filippo, B. Viola, E. Essel, S. Nagel, J. Richter, A. Weihmann, B. Schellbach, H. Zeberg, J. Visagie, M. B. Kozlikin, M. V. Shunkov, A. P. Derevianko, K. Prüfer, B. M. Peter, M. Meyer, S. Pääbo, J. Kelso, A high-coverage genome from a 200,000-year-old Denisovan (Genomics, 2025), doi:10.1101/2025.10.20.683404.

95. K. Prüfer, C. De Filippo, S. Grote, F. Mafessoni, P. Korlević, M. Hajdinjak, B. Vernot, L. Skov, P. Hsieh, S. Peyrégne, D. Reher, C. Hopfe, S. Nagel, T. Maricic, Q. Fu, C. Theunert, R. Rogers, P. Skoglund, M. Chintalapati, M. Dannemann, B. J. Nelson, F. M. Key, P. Rudan, Ž. Kućan, I. Gušić, L. V. Golovanova, V. B. Doronichev, N. Patterson, D. Reich, E. E. Eichler, M. Slatkin, M. H. Schierup, A. M. Andrés, J. Kelso, M. Meyer, S. Pääbo, A high-coverage Neandertal genome from Vindija Cave in Croatia. Science 358, 655–658 (2017).

