## Supplemental Figures and Text for "Interferon regulatory factor 1 confers species- and virus-specific activities of interferon gamma via aconitate decarboxylase 1"

### Supplemental materials.

Fig. S1

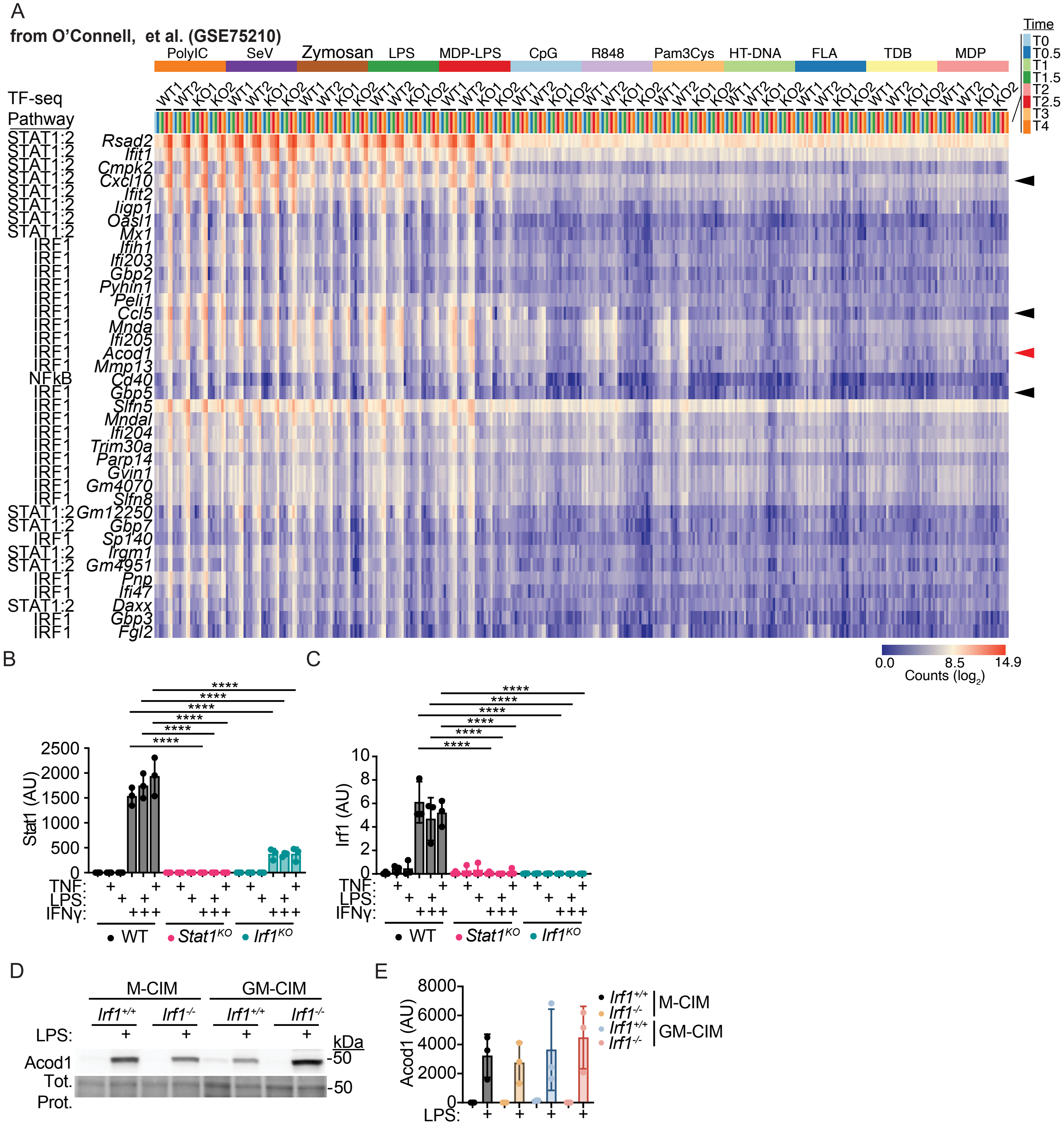

**Fig. S1 legend. A)** Heat map of PAMP-induced genes from O’Connell et al. (GSE75210). *Acod1* (red arrow); co-regulated module (black arrows) as shown in. **B-C)** Quantitation of Stat1 (B) and Irf1 (C) from Fig. 1. **D)** CIM of genotype indicated treated with LPS as indicated. **E**) Quantitation of (D). Data in (B-E) from three independent experiments with mean ±SD; each dot an independent experiment. p-values: ****, $< 0.0001$; not significant, not shown; by 2-way ANOVA for WT vs. KO with Tukey’s post-test (in B, C), or +/+ vs. -/- for each treatment with Sidak’s post-test in (E).

Fig. S2

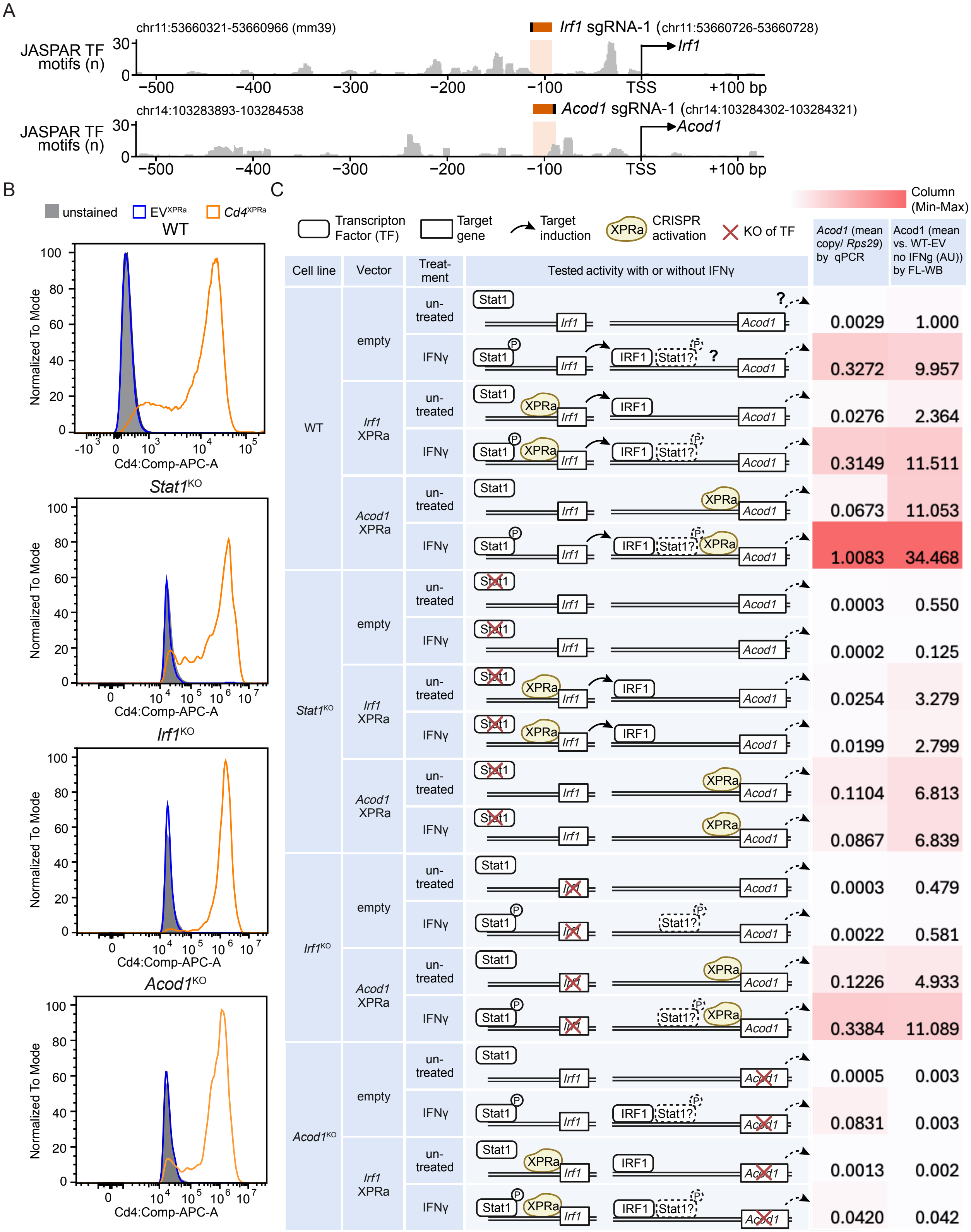



| Cell line | Vector | Treat-ment | Tested activity with or without IFNγ | *Acod1* (mean copy/ *Rps29*) by qPCR | Acod1 (mean vs. WT-EV no IFNg (AU)) by FL-WB |
| --- | --- | --- | --- | --- | --- |
| WT | empty | un-treated | Stat1, *Irf1*, *Acod1*, ? | 0.0029 | 1.000 |
| | | IFNγ | Stat1 P, *Irf1*, IRF1, Stat1? P, ?, *Acod1* | 0.3272 | 9.957 |
| | *Irf1* XPRa | un-treated | Stat1, XPRa, *Irf1*, IRF1, *Acod1* | 0.0276 | 2.364 |
| | | IFNγ | Stat1 P, XPRa, *Irf1*, IRF1, Stat1? P, *Acod1* | 0.3149 | 11.511 |
| | *Acod1* XPRa | un-treated | Stat1, *Irf1*, XPRa, *Acod1* | 0.0673 | 11.053 |
| | | IFNγ | Stat1 P, *Irf1*, IRF1, Stat1? P, XPRa, *Acod1* | 1.0083 | 34.468 |
| $\textit{Stat1}^{KO}$ | empty | un-treated | Stat1, *Irf1*, *Acod1* | 0.0003 | 0.550 |
| | | IFNγ | Stat1, *Irf1*, *Acod1* | 0.0002 | 0.125 |
| | *Irf1* XPRa | un-treated | Stat1, XPRa, *Irf1*, IRF1, *Acod1* | 0.0254 | 3.279 |
| | | IFNγ | Stat1, XPRa, *Irf1*, IRF1, *Acod1* | 0.0199 | 2.799 |
| | *Acod1* XPRa | un-treated | Stat1, *Irf1*, XPRa, *Acod1* | 0.1104 | 6.813 |
| | | IFNγ | Stat1, *Irf1*, XPRa, *Acod1* | 0.0867 | 6.839 |
| $\textit{Irf1}^{KO}$ | empty | un-treated | Stat1, *Irf1*, *Acod1* | 0.0003 | 0.479 |
| | | IFNγ | Stat1 P, *Irf1*, Stat1? P, *Acod1* | 0.0022 | 0.581 |
| | *Acod1* XPRa | un-treated | Stat1, *Irf1*, XPRa, *Acod1* | 0.1226 | 4.933 |
| | | IFNγ | Stat1 P, *Irf1*, Stat1? P, XPRa, *Acod1* | 0.3384 | 11.089 |
| $\textit{Acod1}^{KO}$ | empty | un-treated | Stat1, *Irf1*, *Acod1* | 0.0005 | 0.003 |
| | | IFNγ | Stat1 P, *Irf1*, IRF1, Stat1? P, *Acod1* | 0.0831 | 0.003 |
| | *Irf1* XPRa | un-treated | Stat1, XPRa, *Irf1*, IRF1, *Acod1* | 0.0013 | 0.002 |
| | | IFNγ | Stat1 P, XPRa, *Irf1*, IRF1, Stat1? P, *Acod1* | 0.0420 | 0.042 |

**Fig. S2 legend. A)** Schematic of target promoters for XPRa sgRNA’s relative to predicted TFBS’s. **B)** Validation of XPRa by flow cytometry for surface CD4 expression in WT, in *Stat1*$^{KO}$, *Irf1*$^{KO}$, and *Acod1*$^{KO}$ BV2 cell lines. Note x-axis range differs in WT from others as validation was performed separately on a different cytometer. **C)** Schematic of XPRa combinatorial system and Acod1 mean results from data in Fig 3E-G. Dashed lines for Stat1 symbols represent unknown function tested in the combinatorial system.

Fig. S3

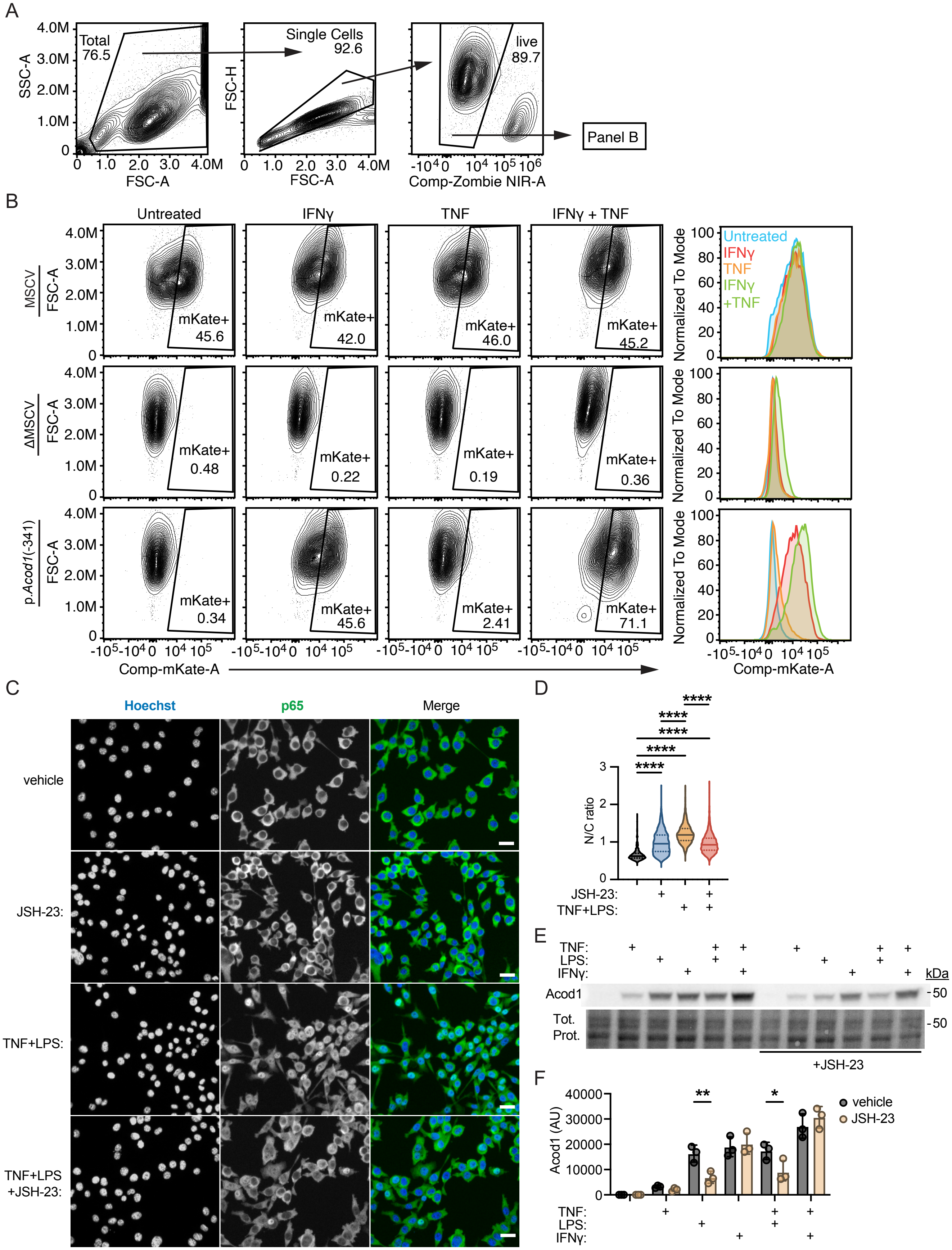


A
SSC-A
4.0M
3.0M
2.0M
1.0M
0
Total
76.5
0 1.0 2.0 3.0 4.0M
FSC-A
FSC-H
Single Cells
92.6
0 1.0 2.0 3.0 4.0M
FSC-A
live
89.7
$-10^4$ 0 $10^4$ $10^5$ $10^6$
Comp-Zombie NIR-A
Panel B
B
Untreated
IFNγ
TNF
IFNγ + TNF
MSCV
FSC-A
4.0M
3.0M
2.0M
1.0M
0
mKate+ 45.6
mKate+ 42.0
mKate+ 46.0
mKate+ 45.2
Normalized To Mode
100
80
60
40
20
0
Untreated
IFNγ
TNF
IFNγ +TNF
ΔMSCV
FSC-A
4.0M
3.0M
2.0M
1.0M
0
mKate+ 0.48
mKate+ 0.22
mKate+ 0.19
mKate+ 0.36
Normalized To Mode
100
80
60
40
20
0
p.*Acod1*(-341)
FSC-A
4.0M
3.0M
2.0M
1.0M
0
mKate+ 0.34
mKate+ 45.6
mKate+ 2.41
mKate+ 71.1
Normalized To Mode
100
80
60
40
20
0
$-10^5$ $-10^4$ 0 $10^4$ $10^5$
$-10^5$ $-10^4$ 0 $10^4$ $10^5$
$-10^5$ $-10^4$ 0 $10^4$ $10^5$
$-10^5$ $-10^4$ 0 $10^4$ $10^5$
$-10^5$ $-10^4$ 0 $10^4$ $10^5$
Comp-mKate-A
Comp-mKate-A
C
Hoechst
p65
Merge
vehicle
JSH-23:
TNF+LPS:
TNF+LPS +JSH-23:
D
****
****
****
****
****
N/C ratio
3
2
1
0
JSH-23: + +
TNF+LPS: + +
E
TNF: + + + + + +
LPS: + + + +
IFNγ: + + + +
kDa
Acod1
-50
Tot. Prot.
-50
+JSH-23
F
Acod1 (AU)
40000
30000
20000
10000
0
**
*
vehicle
JSH-23
TNF: + + +
LPS: + +
IFNγ: + +

**Fig. S3 legend**. **A)** Gating strategy for p.*Acod1* reporters in BV2 cells. **B)** Representative density plots of BV2 cells with indicated reporters and treatments. **C)** p65 nuclear translocation by immunofluorescence in BV2 cells treated as indicated. **D)** Quantitation of nuclear to cytoplasmic (N/C) ratio in (C). **E)** Immunoblot of Acod1 in JSH-23 treated-BV2 (30 µM) cell line treated as indicated. **F)** Quantification (E). Violin plots in (C) are 680-5675 cells from a single experiment. Data mean ±SD from three independent experiments in (F). Scale bar, 30 µM. Adjusted p-values *, <0.05, **, <0.01; ****, <0.0001; by Kruskal-Wallis with Dunn’s multiple comparison test (D), 2-way ANOVA with Šídák's multiple comparisons test (F).

**Supplemental Movie legends: Movie S1-S4**, related to Fig. 6Q-S. Time-lapse imaging of WT (**Movie_S1**), $Stat1^{KO}$ (**Movie_S2**), $Irf1^{KO}$ (**Movie_S3**), and $Acod1^{KO}$ (**Movie_S4**) BV2 cells infected with VSV-GFP, untreated (top row) or treated with IFNγ added 3-4 h before infection, with imaging initiated immediately after infection (0 h). Images were acquired every 2 h for 24 h at 37 °C on a Cytation 7 with a 4x objective. Columns, left to right: bright field; propidium iodide (PI; dead cells); GFP (infected cells); GFP (green) overlaid on bright field. Timer shows time elapsed since the first image (hh:mm:ss). Display ranges are linear and identical for all cell lines, treatments and time points. Scale bar, 500 µm.
